# A testosterone regulated gene program sets neuronal excitable states

**DOI:** 10.64898/2026.12.08.772073

**Authors:** Simón(e) D. Sun, Koki Yamada, Nolwenn Adam, Rebecca Anderson, Shannon Hu, Veronika Kulik, Melody V. Wu, Janis Li, Matthew D. Johnson, Jeffrey K. Ng, VR Arvinden, J. Edward van Veen, Richard D. Palmiter, Tychele N. Turner, Brian C. Trainor, Jessica Tollkuhn

## Abstract

The steroid hormone testosterone modulates behavior and mood^1–5^, and is neuroprotective^6,7^. It signals directly through androgen receptor (AR)^8^, as well as indirectly through estrogen receptor alpha (ERα), following its enzymatic conversion to 17β-estradiol^9^. AR and ERα are hormone-regulated transcription factors, yet the genes regulated by testosterone in the brain remain largely uncharacterized. Here, we apply an epigenomic approach in mice to identify testosterone-responsive gene programs in three brain regions. To resolve the endogenous targets of testosterone under physiological hormone levels, we measure changes in chromatin opening across puberty and integrate with gene expression differences to define a robust cohort of testosterone-regulated genes. This strategy delineates genes upregulated by AR, ERα, or both receptors acting synergistically. Our data show that testosterone selectively tunes genes for neuronal excitability and responsiveness without altering core machinery for neuronal identity or neurotransmission. We identify *Moxd1*-expressing neurons in the posterior bed nucleus of the stria terminalis (BNSTp) as strongly responsive to testosterone, as measured by gene expression and electrophysiology. CRISPR knockdown of *Ar* in BNSTp^*Moxd1*^ neurons selectively attenuates their testosterone-responsive intrinsic physiological properties. Collectively, these results define the genomic targets through which testosterone shapes brain physiology and behavior.

## Introduction

Testosterone (T) is a principal regulator of sex differences in physiology and behavior. The classical organization–activation hypothesis holds that developmental T pulses shape or “organize” the neural circuitry regulating innate reproductive behaviors, while later hormone exposure transiently “activates” those pathways to facilitate behavioral displays^10^. Estrogen, derived from aromatization of T, has been extensively studied as the critical mediator of brain sexual differentiation^11–13^ and as a modulator of behavior and neural activity across the estrous or menstrual cycle^14^. Less is known about how T acts through AR during the activation phase to bring sexually differentiated circuitry online. Across many vertebrates, few behavioral sex differences are apparent before puberty, and in seasonally breeding species, T is low or undetectable outside the breeding season. The rise of T facilitates a coordinated suite of reproduction-associated behaviors: mate seeking, establishing territory, and mating^2,15^. These behaviors reflect a conserved role for T across taxa, and decades of investigation have established the necessity and sufficiency of T and AR in such behaviors in diverse species^16–19^. This conserved biology is now being targeted at scale as T supplementation has risen steeply over the past decade, with the sharpest increases in young men and mid-life women^20,21^. However, the mechanisms by which T enables reproductive behaviors remain poorly understood.

AR and ERα are ligand-gated transcription factors; when the receptor ligand-binding pocket is occupied by hormone, the receptors can be recruited to DNA to regulate gene transcription^22^. Within the brain, AR expression is particularly enriched in the hypothalamus and in limbic regions with which it is connected^23,24^. The transcriptional actions of AR have been dissected most thoroughly in prostate cancer, where genome-wide mapping shows that AR binds predominantly at distal sites, introns and intergenic regions, rather than at gene promoters^25,26^. These sites can lie tens to hundreds of kilobases from the promoter they control, or even within a neighboring gene, making it impossible to infer direct receptor targets from transcriptomic data alone^27^. This use of distal, cell type-specific cis-regulatory elements permits tissue-specific effects on physiology and behavior from a systemic hormonal signal^26,28,29^. Here, we employed an epigenomic approach to define the gene regulatory programs through which T acts on the brain at cell type resolution. We found that T regulates neuromodulatory and excitability genes, while sparing core neuronal identity programs. Through gain and loss of function experiments we observed that T reconfigures neuronal physiology, providing a cellular intermediate between the genomic actions of T and its effects on behavior.

## Results

### Neuronal chromatin accessibility is dynamically shaped by pubertal hormones

To determine the genomic impact of physiological testosterone levels, we leveraged the rise of endogenous testosterone during puberty, and performed ATAC-seq. ATAC-seq identifies regions of accessible, or “open” chromatin, which corresponds to regions of the genome that are available to regulate gene expression, rather than sequestered in chromatin (Fig. 1a). We selected three brain regions known to be important for testosterone-dependent behaviors after puberty: the posterior medial amygdala (MeAp) where the sex of a conspecific is recognized^30,31^, the posterior bed nucleus of the stria terminalis (BNSTp) which reports conspecific sex and is active during mating behavior^32,33^, and the medial preoptic area (mPOA) which is required for mating and for ultrasonic vocalization production towards female conspecifics^34–37^. To enrich for T-responsive neuronal populations, we used a genetic strategy to fluorescently label the nuclei from neurons that express, or have expressed, ERα, as these populations encompass both ERα+ and AR+ neurons in our regions-of-interest (Extended Data Fig. 1a-b)^13^. We isolated labeled nuclei by Fluorescence-Activated Nuclear Sorting (FANS) and performed ATAC-seq on *Esr1*+ neurons from peripubertal (P28), adolescent (P35) and young adult (P50) gonadally-intact males (M) and females (F) (Fig. 1b, Extended Data Fig. 1c-d). An additional P50 control cohort underwent gonadectomies prior to puberty (orchidectomy TTX/ovariectomy OVX). Pair-wise comparisons of chromatin accessibility across sex (M v. F) at each timepoint revealed extensive differentially accessible regions (DARs) at thousands of sites in each brain region by adulthood and that prepubertal gonadectomy collapsed nearly all these sex-variable DARs (sexDARs, edgeR-GLM FDR < 0.05) (Fig. 1c,e). We annotated sexDARs to their nearest gene and found that they were enriched for synaptic function, membrane potential, and steroid hormone regulatory terms by P50 (Fig. 1d-e). These results indicate that sex hormones progressively alter chromatin accessibility through puberty and sexDARs arise from differential levels of endogenous sex hormones.

**Figure 1:**
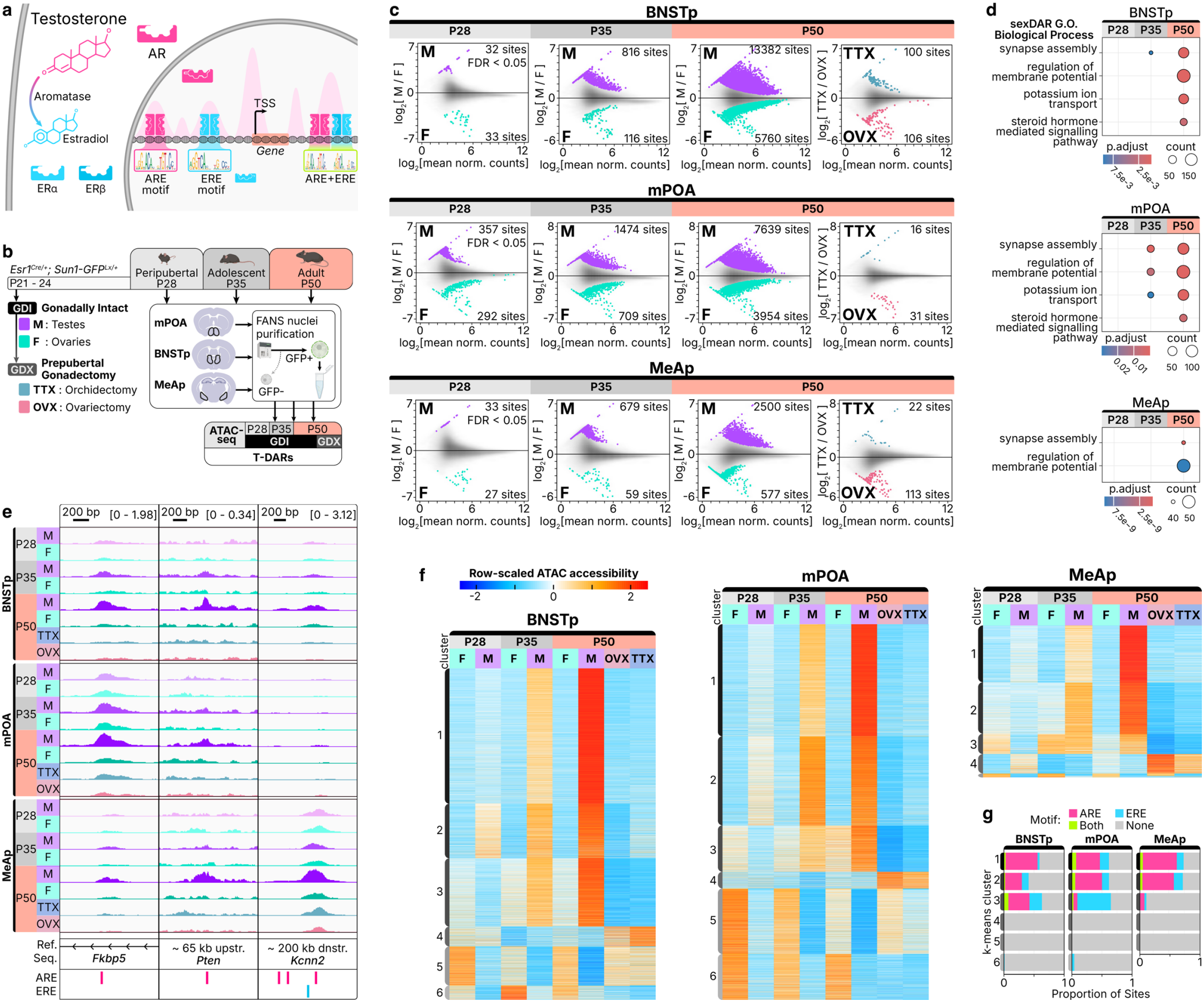
*Esr1+* ATAC-seq across puberty identifies neuronal chromatin regulated by endogenous testosterone. **a,** Summary schematic of testosterone signaling pathways through androgen (AR) and estrogen receptors (ERα and ERβ) affecting chromatin accessibility throughout the genome at specific regions (identified by pink peaks from ATAC-seq experiments), some containing nucleotide sequence motifs (androgen response element: ARE, estrogen response element: ERE), altering the expression of nearby genes. (Transcription start site: TSS) **b,** Schematic of experimental workflow to identify differentially accessible regions of chromatin with direct testosterone regulation (T-DARs). Nuclei from BNSTp, mPOA, and MeAp were taken from *Esr1*-neurons (*Esr1***^Cre/+^;** *Sun1-GFP***^Lx/+^**) across adolescent development (peripubertal P28, adolescence P35, young adult P50) from gonadally intact (GDI) and gonadectomized (GDX) animals for ATAC-seq. Intact animals are testes-intact (M, violet) or ovaries-intact (F, turquoise); Gonadectomized animals are orchidectomized (TTX, blue) or ovariectomized (OVX, red). ATAC-seq was used to define differentially accessible regions (DARs), genomic sites that could be regulated by endogenous T (T-DARs) through identified hormone response elements (HREs). **c,** MA plots of differentially accessible peaks (individual points) more accessible in intact males (M, violet), intact females (F, turquoise), and orchidectomized (TTX, blue), or ovariectomized (OVX, pink) from BNSTp, mPOA, and MeAp at P28, P35, and P50. **d,** Dotplots of enriched gene ontology biological processes terms. **e,** Example tracks of T-regulated genomic sites (individual column) and ATAC-seq peaks near T-REx genes. Top of each column indicates y-axis range (counts per million) and scale bar for example site. Bottom rows show the reference sequence annotation and the location of detected HREs (ARE in magenta, ERE in cyan). **f,** Heatmaps of k-means clustering of all differential sites in the BNSTp, mPOA, and MeAp, with columns ordered by developmental stage and gonadal status. Color indicates row-scaled accessibility of site (blue to red, low to high relative accessibility) (edgeR-GLM, FDR < 0.05). **g,** Proportion of differential sites from each k-means cluster (from **f**) containing HRE motifs (ARE in magenta, ERE in cyan, both in chartreuse, differential sites with neither in gray).

Using a generalized linear model, we assessed the dynamics of chromatin opening in each brain region across all eight conditions and detected 13320, 14041, and 2412 pubertally dynamic DARs in the BNSTp, mPOA, and MeAp respectively (edgeR-GLM, FDR < 0.05). K-means clustering identified 3 clusters in each region with pronounced opening in intact males, concomitant with the progression of puberty. These sites were closed in intact females, gonadectomized males (TTX), and females (OVX), demonstrating their T-dependence (Fig. 1f, Extended Data Fig. 2c) and were more likely found not at promoters compared to all called peaks (Extended Data Fig. 2f). AREs were identified in clusters 1, 2, and 3 from all regions (Fig. 1g). In addition to ARE-containing sites that overlapped with sites identified in mouse epididymis, prostate, and kidney by ChIP-seq^26^, we found 3870 sites unique to brain (Extended Data Fig. 2h-i). EREs were also found in clusters 1-3 in all regions, 43% of which corresponded to sites identified by CUT&RUN^13^ from these same brain regions (Extended Data Fig. 2g). Unexpectedly, differentially opened sites in females (clusters 4, 5, and 6 in the BNSTp and mPOA, and clusters 4 and 5 in the MeAp) lacked ERE enrichment, save for cluster 6 in the mPOA (Fig. 1g). Instead, these clusters were enriched for Fos::Jun or Egr1 motifs (Extended Data Fig. 2e). Additionally, comparison of intact ovaries v. ovariectomized (F v. OVX) revealed the presence of ERE-opening in females during puberty, as expected, but as the majority of these sites were also opened in males (Extended Data Fig. 2a-b), they corresponded to sites in M-opening clusters 1-3 (Extended Data Fig. 2d). We designated all M-opened sites that contained an ARE or ERE peak as “T-DARs” – differentially accessible regions with direct testosterone regulation.

### Cell type-specific programs of male-biased gene expression

We next sought to identify testosterone-responsive gene expression programs. Changes in chromatin accessibility do not necessarily lead to detectable changes in the RNA transcripts of associated genes^38–40^. We therefore performed snRNA-seq in *Esr1+* neurons from P50 intact males (M) and females (F) mice, to detect genes with increased expression in males (Fig. 2a, Extended Data Fig. 3a). *De novo* region-specific clustering broadly resulted in transcriptional cell-types corresponding to previous work in our regions-of-interest^13,41–44^ (Extended Data Fig. 3b-c). Relevant published datasets lacked either the cell numbers, read-depth, and/or experimental conditions to detect differentially-expressed genes across sex (sexDEGs) with cluster-specific resolution^42,43,45,46^. In contrast, our per cluster pseudobulk analysis detected 3001, 1287, and 817 unique sexDEGs (*p*_adj_ < 0.1 and |log_2_FC[M/F]| > 0.5, Fig. 2b) in the BNSTp, mPOA, and MeAp respectively. 97.3% of sexDEGs were called in approximately one third of clusters within each region; these clusters are highlighted in subsequent analyses. Most neurons expressed *Ar, Esr1*, and/or *Pgr* (Extended Data Fig. 3c), with mean *Ar* expression correlating with a higher predicted number of male-biased genes in the BNSTp and MeAp, and *Esr1* levels driving male bias in mPOA (Extended Data Fig. 4a).

**Figure 2:**
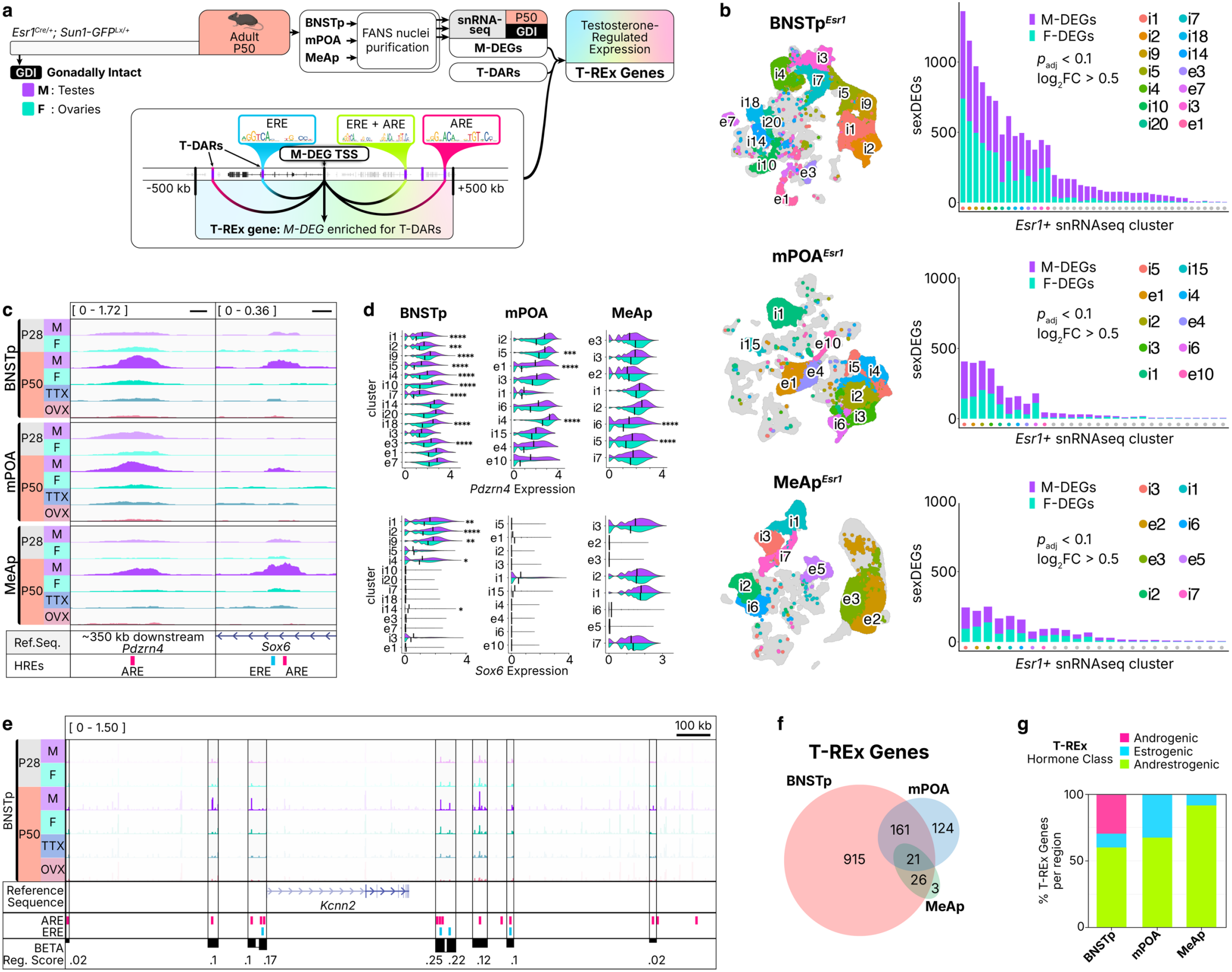
Integrating *Esr1+* ATAC-seq and snRNA-seq identifies direct target genes upregulated by testosterone. **a,** Top: Schematic of experimental workflow to identify genes with Testosterone-Regulated Expression (T-REx). Nuclei from BNSTp, mPOA, and MeAp were taken from *Esr1*-neurons (*Esr1*^Cre/+^; *Sun1-GFP*^Lx/+^) for snRNA-seq to determine male-biased differentially expressed genes (M-DEGs) from gonadally intact (GDI) adults (P50). Integration of M-DEGs with T-DARs identifies genes with Testosterone-Regulated Expression (T-REx). Bottom: Definition of T-REx gene: an M-DEG with a high regulatory potential score for nearby T-DARs located in a ±500 kb window of its transcription start site (TSS). A T-REx gene is called when a M-DEG is enriched for T-DARs above background expectation (see Extended Data Fig. 4b). **b,** Left: Uniform manifold approximation and projection (UMAP) visualizations of snRNA-seq of *Esr1*-expressing neurons in the BNSTp, mPOA, and MeAp from P50 intact animals. *De novo* cell-type clusters with the highest numbers of male-biased genes (M-DEG, top third), colored and named. Right: differentially expressed genes across sex (sexDEGs) by cell-type clusters, ordered by number of male biased genes (M-DEGs). Legend indicates short name for clusters from top third number of M-DEGs. **c,** Example tracks of T-DARs from P28 and P50 in the BNSTp, mPOA, and MeAp. Top of each column indicates y-axis range (counts per million) and scale bar for example site. Bottom rows show the reference sequence annotation and the location of detected HREs (ARE in magenta, ERE in cyan). **d,** Split violin plots of example M-DEGs *Pdzrn4* and *Sox6* expression across clusters (rows) in each region (columns), split by sex (intact males (M) in violet, intact females (F) in turquoise). Stars indicate significance of the M-DEG in each cluster (log_2_FC > |0.5|, * *p*_adj_ < 0.05, ** *p*_adj_ < 0.01, *** *p*_adj_ < 0.001, **** *p*_adj_ < 0.0001) for clusters called by BETA analysis. **e,** Example ATAC-seq tracks of T-DARs around the T-REx gene *Kcnn2* from the BNSTp with Reference Sequence, HRE annotations (ARE, magenta; ERE, cyan), and BETA analysis regulatory potential score. Non-T-DAR regions faded for legibility. **f,** Euler diagram of T-REx genes across the BNSTp (red), mPOA (blue), and MeAp (green). **g,** Percentage of T-REx genes by androgenic (ARE, magenta), estrogenic (ERE, cyan), and andrestrogenic (both, chartreuse) classes in each region.

### Integration of chromatin accessibility and gene expression defines testosterone-regulated genes in the brain

To determine which male-biased genes (M-DEGs) were directly regulated by T, we integrated our ATAC-seq and snRNA-seq data using Binding and Expression Target Analysis (BETA, Fig. 2a)^13,47,48^. Within each cell type across BNSTp, mPOA, and MeA, BETA reported the likelihood that T-DARs in each brain region drove the male-biased expression of nearby M-DEGs, calculated as a distance-weighted sum of T-DARs ±500 kb from a gene’s transcription start site (TSS) (Fig. 2c-d,e, Extended Data Fig. 4b, see Methods). This analysis revealed 1250 genes with direct Testosterone-Regulated Expression (T-REx) (Fig. 2f). We classified T-REx genes based on the composition of their associated T-DARs: “androgenic” for genes associated with only AREs, “estrogenic” for only EREs, and “andrestrogenic” for both (Fig. 2g). Unexpectedly, although most T-opened sites contained AREs, most T-REx genes were andrestrogenic, indicating that masculinized gene expression could occur through the synergistic actions of AR and ERα in the same cells at distinct genomic locations, or also through cell type-selective receptor actions. We confirmed T signaling through EREs in the adult male BNSTp with the Neuro-seeER reporter: a viral dual reporter that labels Cre-expressing cells with FusionRed, and estrogen-responsive cells with GFP^49^. Intact males showed comparable numbers of double-positive cells to proestrus females (Extended Data Fig. 4c-e), indicating that aromatization of testosterone into estradiol promotes ERα (or ERβ) signaling through EREs in adult males. Together with our assays of chromatin accessibility across adolescence, these results suggest that neuronal estrogenic gene expression – whether through serum estradiol (Extended Data Fig. 2a-b,g) or local aromatization of T – is convergent across sex while additional signaling through AR-AREs establishes divergent gene expression programs^50^.

T-REx gene sets were largely region-specific, with the BNSTp having the most genes, and a small shared core of 21 genes common to all three regions (Fig. 2f). These core genes, which include *Lamp5, Pdzrn4*, and *Cdh4*, showed male-biased expression in both inhibitory and excitatory cell types, suggesting the possibility for widespread responsiveness to T regardless of cell type, beyond the brain regions surveyed here (Extended Data Fig. 4f). Most T-REx genes were highly specific in their T-responsiveness. For example, *Sox6, Chd7,* and *Crhr2*, showed overall restricted expression (Fig. 2d, Extended Data Fig. 4g), while genes such as *Camk2d* and *Gria1* were broadly expressed, with T-responsiveness restricted to select cell types expressing higher levels of *Ar* and *Esr1* (Extended Data Fig. 4h). These results establish a robust cohort of genes regulated by testosterone in neurons.

### Human conservation and disease relevance of T-REx genes

We explored potential relevance of T-REx genes to human disease. Sequence conservation of transcription factor binding sites is a strong predictor of function^51^, and we therefore asked if T-opened AREs and EREs showed sequence conservation in humans. We find that over half of motifs are conserved between mouse and human (Fig. 3a) and that the majority of T-REx genes possessed at least one conserved hormone response element (Fig. 3b). Disease ontology enrichment of T-REx genes identified autism spectrum disorder and substance dependence; both of which show increased incidence in males (Fig. 3c-d)^52,53^. Androgenic T-REx genes were particularly enriched for substance and drug dependence genes. Example autism-associated genes *Dscam* and *Myt1l* and substance dependence-associated gene *Oprm1* are shown in Fig. 3e. We investigated the mouse orthologs of genes identified by the Autism Sequencing Consortium as having *de novo* mutations predominantly in individuals with autism (ASD, 36 genes) and/or developmental delay (DD, 82 genes)^54^, and identified 14 as T-REx genes. Notably, T-REx genes showed significant enrichment of ASD predominant, but not DD predominant genes (Fig. 3f). We also observed enrichment of T-REx genes in the larger set of *de novo* and inherited mutations from the Simons Foundation Powering Autism Research for Knowledge (SPARK) cohort^55^ (40 T-REx of 298 genes) (Extended Data Fig. 5a). Recent relevant human datasets lacked sex-balanced samples, which precluded investigation of male-biased expression of T-REx genes^56,57^. Nevertheless, our data show that most neural T-Rex genes (84%) identified in mouse are associated with at least one and up to fourteen conserved AREs or EREs (Fig. 3b), suggesting conservation of T-regulation in human brain, as has been observed with conserved AREs in prostate^58^.

**Figure 3:**
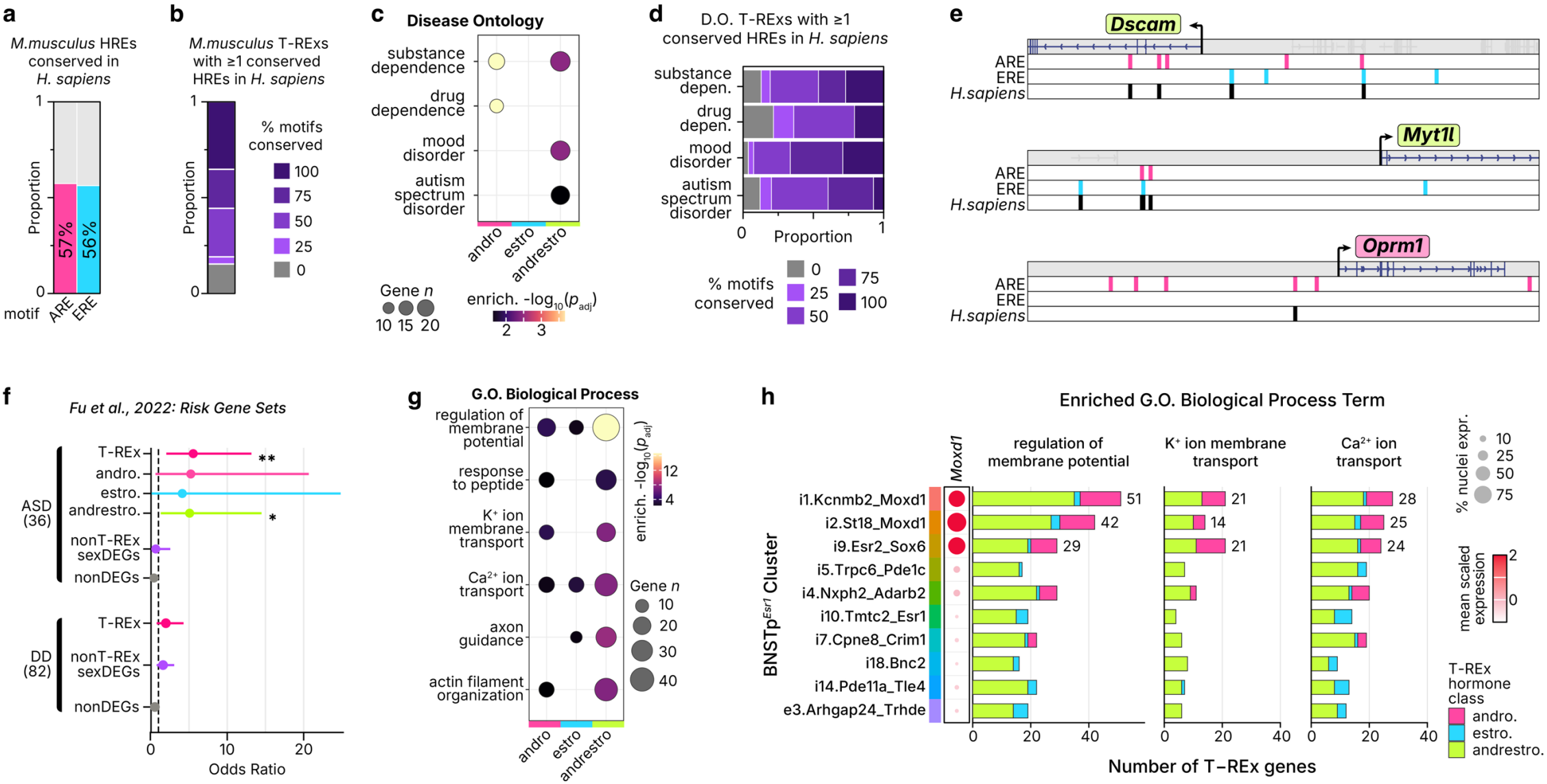
Conservation, disease, and functional profiling of T-REx genes. **a,** Proportion of *Mus musculus* T-DARs conserved in *Homo sapiens*, by response element. **b,** Proportion of *M. musculus* T-REx genes with at least one conserved HRE in *H. sapiens* split by quartile of percentage of motifs conserved. **c**, Top disease ontology enrichment terms of T-REx genes by hormone class. **d,** Proportion of disease ontology associated T-REx genes with at least one conserved HRE in *H. sapiens* split by quartile of percentage of motifs conserved. **e,** Select *Mus musculus* genomic loci associated with T-REx genes (T-REx gene models in blue, other genes in gray), TSS location (arrow), and with raster tracks of associated HREs and their conservation in *H. sapiens* genome. **f,** Odds-ratio and confidence intervals of enrichment for ASD predominant or DD predominant^54^, with T-REx genes (red), androgenic T-RExs (magenta), estrogenic T-RExs (cyan), and andrestrogenic T-RExs (chartreuse), non T-REx sexDEGs (violet), and non-differentially expressed genes (gray). Dotted black line indicates odds ratio of 1. Tested by Fisher’s Exact Test with BH correction. * *p*_*adj*_ < 0.05, ** *p*_*adj*_ < 0.01. **g,** Gene ontology, biological process enrichment terms of T-REx genes split by hormone class. **h,** Stacked bar plots of number of T-REx genes in gene ontology category by BNSTp^*Esr1*^ cluster, T-REx hormone class, with dotplot of cluster *Moxd1* expression.

### Role of T-REx genes in neuronal function

We evaluated the composition of the T-REx gene set to begin to characterize the functional effects of T and the specificity of its targets (Fig. 3g). The T-REx repertoire was highly varied across cell types, demonstrating that the systemic T signal generates cell type-specific gene expression patterns across a circuit, rather than invoking a general program across inhibitory populations. However, 39 genes were T-regulated in 10 or more cell types including *Pgr*, the gene for progesterone receptor, which is an ERα target across tissues, as well as *Sv2c*, an essential regulator of vesicular dopamine homeostasis that may underlie the established effects of testosterone on dopamine release and the mesolimbic reward system. Notably, *Sv2c* is also associated with Parkinson’s disease, which is more common in men compared to women^59^. Further examination of variable T-REx programs revealed several neuropeptide receptor genes as well as enzymes that process or degrade neuropeptides; however no genes encoding neuropeptide ligands were T-regulated (Fig. 3g, Extended Data Fig. 5b). This suggests that T modulates the capacity of cells to respond to neuropeptides but does not upregulate their release^60^. Similarly, T-REx genes included many auxiliary and modulatory neurotransmitter receptor subunits while dominant subunits for NMDA (*Grin1*)^61^ or AMPA (*Gria2*)^62^ receptors were not altered. Likewise, neurotransmitter identity genes *Slc32a1* (VGAT synthesis) and *Gad1*/*Gad2* (GABA synthesis) were also invariant. T-REx genes included an abundance of pore-forming subunit genes for high-voltage activated L- and low-voltage activated T-Type calcium channels, which tie neuronal activity to gene expression^63–65^, synaptic plasticity^66,67^, enable burst firing patterns^68^, and are linked to autism^69,70^. Moreover, T-REx genes were enriched for several potassium channel genes but not sodium channels (Fig. 3g-h), suggesting that T does not directly dictate whether an action potential occurs, but rather how neuronal depolarization is interpreted by both altering activity-dependent calcium signaling and firing responses^71–74^. These data position T as a regulator of neuronal states via selective tuning of gene expression.

### Testosterone modulates excitable properties of BNSTp^*Moxd1*^ neurons

Recent electrophysiological studies of BNSTp^*Esr1*^ neurons indicate that these populations would not show robust sex differences in excitability^75^ as predicted by our functional characterization of T-REx genes, likely due to heterogeneous cell-type specific effects of T. Indeed, our analyses highlighted BNSTp^*Esr1*^ clusters i1, i2, and i9 as the most T-responsive neurons, with substantive T-REx gene enrichment for the functional ontologies of membrane potential and various ion conductances. These clusters express the gene *Moxd1* (Fig. 3h, Extended Data Fig. 3b), a marker for a cell type known to be more abundant in the BNSTp and mPOA of males^13,76,77^ and that includes sub-populations involved in mating behaviors^42,78,79^. To investigate the effects of T on the excitability of BNSTp^*Moxd1*^ neurons, we first generated a Cre knock-in mouse line: *Moxd1*^*Cre:GFP*^ (Methods) (Extended Data Fig. 5c) and crossed it to the *Ai14* reporter line to visualize *Moxd1*^*Cre+*^ neurons for electrophysiological recording in acutely prepared brain slices (Extended Data Fig. 5d-e). We recorded BNSTp^*Moxd1*^ neurons across the endogenous pubertal hormone surge, from juvenile (Jv.) and adult (Ad.) gonadally intact females (F) and males (M) using somatic current clamp (Fig. 4a) and observed two qualitatively distinct responses to current injections (Extended Data Fig. 6a). We categorized the majority (85%) as “regular spiking” neurons (BNSTp^*Moxd1-RS*^), which fired spike trains when depolarized. The other we termed “spiking with afterdepolarization” (BNSTp^*Moxd1-sAD*^) and were observed more frequently in adult males (Extended Data Fig. 6f, see Methods for additional characterization).

**Figure 4:**
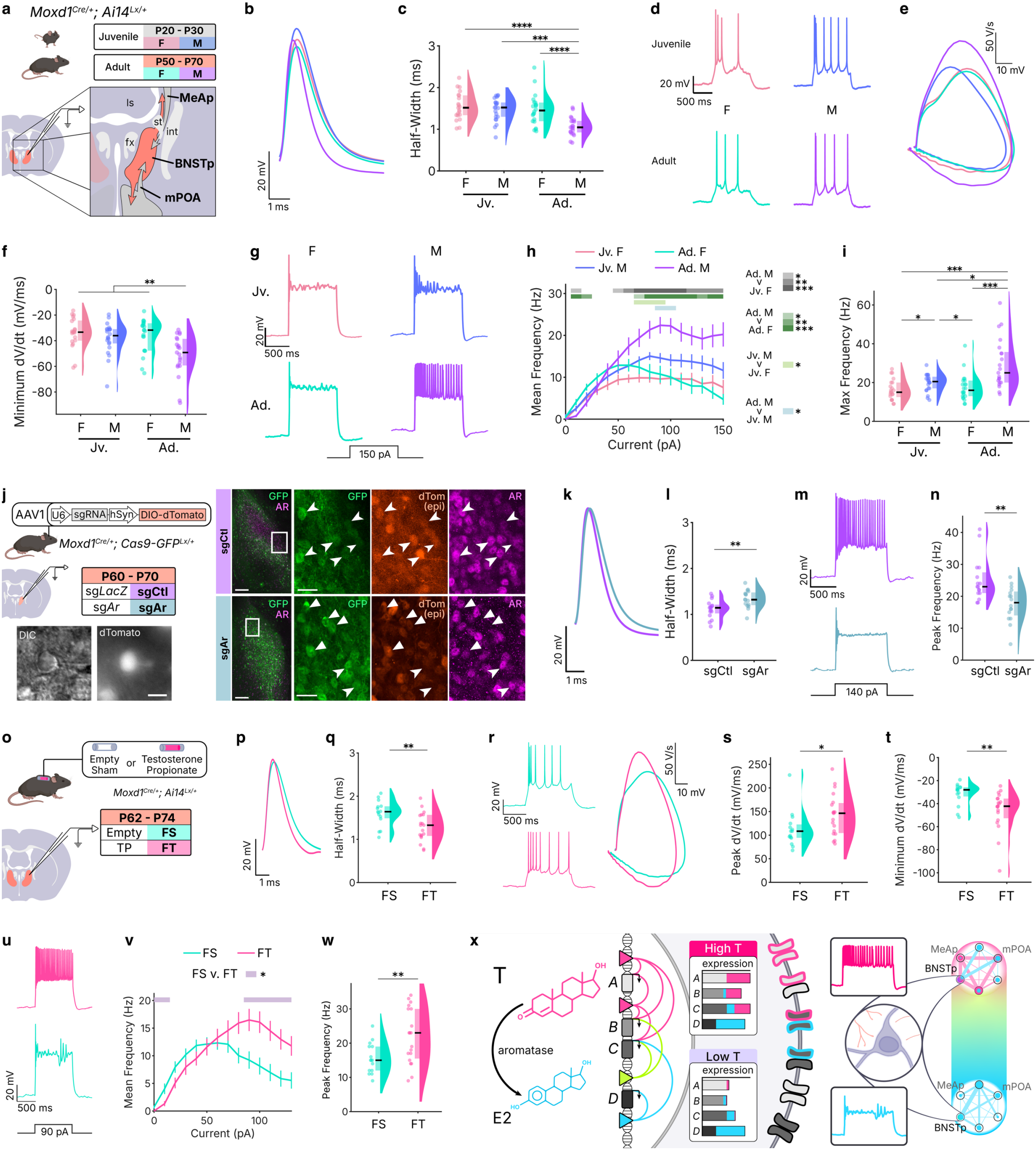
Testosterone modulates the excitable properties of BNSTp^*Moxd1*^ Neurons. **a,** Schematic of *ex vivo* whole-cell patch clamp electrophysiology of BNSTp^*Moxd1*^ neurons from juvenile (Jv.), Jv. intact female (Jv. F, red), Jv. intact male (Jv. M, blue), adult female (Ad. F, turquoise), and adult male (Ad. M, violet) *Moxd1;Ai14* animals. **b,** Mean waveforms of rheobase first spikes. **c,** Raincloud plot of spike duration measured as width at half-maximum (half-width). **d,** Example rheobase response voltage traces from recorded BNSTp^*Moxd1*^ neurons. **e,** Rheobase first spike phase portraits of left traces, aligned to threshold. **f,** Raincloud plot of minimum d*V*/d*t* of rheobase first spike. **g,** Representative voltage traces of BNSTp^*Moxd1*^ neurons injected with 1 s of 150 pA depolarizing current. **h,** Mean and S.E.M. frequency-current (*F-I*) curves from BNSTp^*Moxd1*^ neurons with colored bars above indicating periods of significant difference between groups. **i,** Raincloud plots of peak firing frequency elicited from BNSTp^*Moxd1*^ neurons injected with depolarizing current in increasing 10 pA increments. (*n* = cells, *N* = animals, Jv. F: *n* = 21, *N* = 5; Jv. M: *n* = 22, *N* = 5; Ad. F: *n* = 22, *N* = 7; Ad. M: *n* = 21, *N* = 8). **j,** Left: Schematic of *ex vivo* electrophysiology of BNSTp^*Moxd1*^ neurons from *Moxd1*^*Cre/+*^; *Cas9-GFP*^*Lx/+*^ adult intact male (M) animals injected with CRISPR gRNA guides against *LacZ* (control sgCtl, violet) or *Ar* (sgAr, blue) and Cre-dependent dTomato, with representative images of neuron in whole-cell configuration. Right: Representative maximum intensity projections of immunofluorescence of GFP (green) and AR (magenta) from adult males with control sgRNA (sgCtl, top) or *Ar* sgRNA (sgAr, bottom). White boxes indicate regions in adjacent maximum intensity projections of GFP immunofluorescence, dTomato epifluorescence (orange) and AR immunofluorescence. Arrowheads indicate AR-positive cells, triangles in sgAr indicate AR-negative cells. Scale bars 100 μm in overview images, 20 μm in magnified images. **k,** Mean waveforms of rheobase first spikes from adult male with control sgRNA (sgCtl, top) or *Ar* sgRNA (sgAr, bottom) animals. **l,** Raincloud plot of rheobase first spike durations from adult male with control sgRNA (sgCtl, top) or *Ar* sgRNA (sgAr, bottom) animals. **m,** Representative voltage traces of BNSTp^*Moxd1*^ neurons in response to 140 pA current injection from adult male with control sgRNA (sgCtl, top) or *Ar* sgRNA (sgAr, bottom) animals. **n,** Raincloud plot of peak firing frequency elicited from recorded BNSTp^Moxd1^ neurons from adult male with control sgRNA (sgCtl, top) or *Ar* sgRNA (sgAr, bottom) animals. (sgCtl: *n* = 16, *N* = 4; sgAr: *n* = 16, *N* = 5). **o,** Schematic of *ex vivo* electrophysiology of adult intact female animals 2 w after chronic empty implant (FS, turquoise) or TP implant (FT, magenta). **p,** Mean waveforms of rheobase first spikes from intact female with sham control implant (FS) or TP implant (FT) animals. **q,** Raincloud plot of rheobase first spike durations from intact female with sham control implant (FS) or TP implant (FT) animals. **r,** Left: Example voltage traces of rheobase responses from recorded BNSTp^*Moxd1*^ neurons from intact female with sham control implant (FS) or TP implant (FT) animals. Right: Rheobase first spike phase portraits of left traces, aligned to threshold. **s,** Raincloud plot of peak d*V*/d*t* of rheobase first spike of BNSTp^*Moxd1*^ neurons from intact female with control implant (FS) or TP implant (FT) animals. **t,** Raincloud plot of minimum d*V*/d*t* of rheobase first spike of BNSTp^*Moxd1*^ neurons from intact female with sham control implant (FS) or TP implant (FT) animals. **u,** Representative voltage traces of BNSTp^*Moxd1*^ neurons from intact female with sham control implant (FS) or TP implant (FT) animals injected with 1 s of 90 pA depolarizing current. **v,** Mean and S.E.M. F-I curves of BNSTp^Moxd1^ neurons from intact female with sham control implant (FS) or TP implant (FT) animals with colored bar above indicating *post-hoc* significant difference. **w,** Raincloud plots of peak firing frequency elicited by BNSTp^Moxd1^ recorded neurons from intact female with sham control implant (FS) or TP implant (FT) animals. (FS: *n* = 15, *N* = 5; FT: *n* = 19, *N* = 6). **x,** Model of testosterone (T) modulation of neuronal excitability. T, through its receptor AR and through ERα and/or ERβ after conversion to E2 by aromatase, interacts with the genome at hormone response elements (colored triangles) to control the expression of target T-REx genes (*A, B, C, D*). This differential expression of genes, many of which encode for various voltage- and calcium-dependent ion channels shapes differential neuronal excitability profiles in specific subpopulations in brain regions of the Social Behavior Network (circles in hexagon network schema), to support reproductive behaviors. * *p*_adj_ < 0.05, ** *p*_adj_ < 0.01, *** *p*_adj_ < 0.001, **** *p*_adj_ < 0.0001. 2-way or 1-way ANOVA for normal distributions, (raw or log-transformed) passing Shapiro-Wilk normality test with Tukey HSD post-hoc correction. Nonparametric significance by Mann-Whitney U-test and post-hoc Benjamini-Hochberg corrected testing. FI-curves globally tested with linear mixed-effects model by cells and per animal-nested, post-hoc comparisons by U-test with BH corrections, with significant periods indicated by bars.

BNSTp^*Moxd1-RS*^ neurons in adult males (Ad. M) exhibited spiking responses strikingly divergent from those in females (F) and juvenile males (Jv. M). Their first spike at the minimal current injection to spike (rheobase, Fig. 4b) had shorter durations (Fig. 4c), depolarized (peak d*V*/d*t*, Extended Data Fig. 6g), and repolarized (minimum d*V*/d*t*, Fig. 4d-f) faster, indicating differential voltage-gated conductances in adult males. BNSTp^*Moxd1-RS*^ neurons in adult males could also sustain firing with larger current injections (Fig. 4g-h, Extended Data Fig. 6h) and reached higher peak firing frequencies than all other conditions (Fig. 4i). We identified a modest negative power law correlation between spike duration and peak firing rates across all recorded neurons (Extended Data Fig. 6i). Rheobases trended higher and resting potential trended lower in BNSTp^*Moxd1-RS*^ in adult males. We also observed lower input resistances in BNSTp^*Moxd1-RS*^ in adult males while other biophysical properties were unchanged (Extended Data Fig. 6j-n). These results suggest that endogenous T both reconfigures and tunes the excitable properties of BNSTp^*Moxd1*^ neurons.

### Androgen receptor tunes specific components of testosterone-modulated excitability

We wished to determine the distinct contributions of AR to the excitable properties of adult male BNSTp^*Moxd1*^ neurons. To this end, we employed CRISPR mutagenesis to knock down *Ar* levels in BNSTp^*Moxd1*^ neurons in gonadally intact adult males (sgAr), comparing their excitability to neurons recorded in intact males injected with control guide RNA (sgCtl) (Fig. 4j, Extended Data Fig. 6o-p). In sgAr males, BNSTp^*Moxd1-RS*^ first spikes at rheobase had elongated durations and slower repolarization rates compared to BNSTp^*Moxd1-RS*^ responses in control (sgCtl) (Fig. 4k-l) while peak depolarization rates were unaffected (Extended Data Fig. 6q-s). BNSTp^*Moxd1-RS*^ neurons with *Ar* knock-down (sgAr) also sustained lower peak firing rates and reached depolarization block before BNSTp^*Moxd1-RS*^ neurons in controls (Fig. 4m-n, Extended Data Fig. 6t-u). The negative power law relationship between rheobase spike duration and peak firing frequency persisted (Extended Data Fig. 6v) suggesting that T-regulation of potassium channels through AR contributes to higher sustained firing rates in BNSTp^*Moxd1-RS*^ neurons^124^. Other biophysical parameters remained unchanged (Extended Data Fig. 6w-aa). These findings demonstrate that androgenic testosterone signaling tunes specific parameters of neuronal excitability, namely spike repolarization and the firing rates it permits, consistent with the enrichment of potassium channels in androgenic T-REx genes, particularly in BNSTp^*Moxd1*^ neurons^71–74^ (Fig. 3g-h).

### Exogenous testosterone masculinizes BNSTp^*Moxd1*^ excitability

BNSTp^*Moxd1*^ neurons are involved in multiple stages of reproductive behavior^78,79^. To determine if testosterone supplementation could modulate excitability of relevant neuronal populations, we recorded BNSTp^*Moxd1*^ neurons in brain slices prepared from intact adult females chronically implanted with testosterone propionate (FT) or an empty sham implant as control (FS) (Fig. 4o). We encountered both types of BNSTp^*Moxd1*^ neurons (Extended Data Fig. 7a-e) with BNSTp^*Moxd1-sAD*^ neurons trending more frequent in T-supplemented females (FT, Extended Data Fig. 7e). As in adult male animals, first spikes at rheobase in T-supplemented BNSTp^*Moxd1-RS*^ neurons were shorter in duration (Fig. 4p-q) and depolarized and repolarized faster than in sham implanted female animals (Fig. 4r-t). T-supplemented BNSTp^*Moxd1-RS*^ neurons also sustained firing to larger depolarizing currents (Fig. 4u-v, Extended Data Fig. 7f) and reached higher peak firing rates (Fig. 4w), again with a negative power law relationship between rheobase spike duration and peak firing rates (Extended Data Fig. 7g). Rheobase was higher and resting potential lower in BNSTp^*Moxd1-RS*^ neurons from T-supplemented female animals (FT) compared to sham control (FS), while other biophysical properties did not change (Extended Data Fig. 7h-l). In another cohort of animals, we confirmed that our T supplementation masculinized reproductive behaviors and serum T levels (Extended Data Fig. 7m-q). Collectively, these results reveal that modulating the excitable states of neuronal subpopulations (Fig. 4x) is a plastic physiological substrate for T’s action on the genome and the consequent increase in motivated behaviors.

## Discussion

These data identify molecular and cellular mechanisms through which T modulates the neural substrates supporting sex-variable social behavior. We show that T regulates gene expression programs that alter neuronal excitability in a cell-type-specific manner, illustrating how a systemic endocrine signal can tune discrete neuronal subpopulations distributed across multiple nodes of the social behavior network^80^. Using CRISPR-mediated knockdown of *Ar*, we further demonstrate that specific components of the T response can be dissociable by hormone receptor, namely spike repolarization and maximal firing rate are AR-dependent, consistent with the androgenic enrichment of potassium channel genes. Together, these findings support a model in which T, and likely other hormones, coordinates network state to permit context-appropriate behavioral displays when hormone levels are elevated. The neural T-REx genes defined here thus provide an entry point for dissecting the causal mechanisms underlying the diverse physiological and behavioral outcomes of T signaling. Although our functional characterization focused on ion conductances, other candidates identified here, including synaptic scaffolding proteins, cell adhesion molecules, and transcription factors, are likely to contribute to the myriad consequences of T signaling; establishing how individual T-REx effectors shape T-modulated behaviors will require cell-type-specific manipulation of each gene. Because hormone receptor target genes are often shared across tissues, the T-REx repertoire, which includes genes encoding lipid metabolic enzymes, cytoskeletal proteins, and glycosylation enzymes, may also inform our understanding of T action outside the brain.

Sequence conservation of AREs and EREs suggests that T-REx genes are likely hormone-responsive in humans and could underlie the widely-reported effects of hormone therapies on mood and behavior^4,81–83^. Moreover, these candidates may provide mechanisms of risk or resilience to the many neuropsychiatric and neurodegenerative conditions that present differently in women and men. We note that the reported male bias in autism diagnosis is greatest among individuals with social communication deficits and no intellectual disability, though this gradient is at least partly attributable to ascertainment in females, rather than to differences in underlying liability^52,84,85^. However, differences in presentation also point to sex-associated variability in the underlying function of social circuitry. Accordingly, we find that several autism risk genes are T-responsive within brain regions that regulate social behavior.

Although rodent brain sexual differentiation is principally driven by aromatization of T into estrogen, primate brain sexual differentiation is thought to be predominantly AR-dependent^86,87^. However, as we show here, AR upregulates aromatase and the *Ar* gene possesses conserved EREs, suggesting that maximal T signaling has a local estrogenic component^88,89^. Whereas rodent developmental T exposure is limited to around the time of birth, humans undergo prolonged elevation of T during gestation (peaking at weeks 13-16)^90^ and again in infancy (peaking at 1-3 months and declining to prepubertal levels by approximately 6 months)^91,92^. These developmental T surges could mark critical periods for human brain sexual differentiation, during which genetic variation at ARE or EREs may tune the magnitude of hormone-responsive gene expression. We expect that such variation contributes to the broad spectrum of individual outcomes in brain development and behavior, with a subset shifting liability far enough to alter risk of, or resilience to, clinical relevance. Because developmental testosterone exposure across these windows differs severalfold with gonadal composition^93,94^, we predict that the consequences of HRE variation will scale with that exposure, detectable as a sex-by-genotype interaction.

The prevalence of andrestrogenic T-REx genes suggests functional convergence of ovarian and testicular hormones on shared gene programs. Indeed, T-REx genes have been reported as estrous-cycle regulated in the hypothalamus^95–97^ and medial prefrontal cortex^98^. While the regions profiled here possess strong expression of both receptors and aromatase, other brain nuclei show low aromatase and stronger differences in the ratio of receptor expression. More AR is found in premammillary nucleus, brainstem, and hippocampal formation, and more ERα in the lateral habenula and paraventricular thalamus ^23,99,100^. Such receptor bias may contribute to sex-variable neurophysiology in populations with no anatomical sexual dimorphism. Variation in expression patterns of hormone receptors across species has been proposed to be a driver of behavioral evolution^101–103^, including the hypothesis that the cellular machinery of steroid hormones evolves within target tissues to diversify reproductive phenotypes^15^. We suggest that HRE sequence variation within and across species provides an additional source of behavioral and physiological plasticity^128^, affording the capacity to adapt both within a lifetime and across evolutionary time.

## Author Contributions

J.T. and S.D.S. conceived and designed the study and wrote the manuscript. S.D.S performed all ATAC-seq and electrophysiology experiments and analyzed the resulting data. K.Y. cloned sgRNAs and performed associated stereotactic injections. V.K. and K.Y. performed nuclei isolation and sample prep for snRNA-seq experiments. S.D.S., V.K. and M.V.W. performed all dissections for genomic experiments. R.A. analyzed all snRNA-seq data, carried out ASD gene enrichment analyses, and wrote the affiliated Methods. S.D.S. performed ATAC-seq and snRNA-seq integration and analyses and wrote affiliated methods. N.A., S.D.S. and M.D.J. performed gonadectomy and implant surgeries. K.Y. and J.L. performed histology experiments. J.L. performed Neuro-seeER stereotactic injections and affiliated histology. J.E.V. designed and generated the Neuro-seeER AAV. R.D.P generated the *Moxd1*-Cre mouse line. T.N.T., J.K.N. and A.V.R. carried out mammalian conservation analyses and wrote the affiliated Methods. N.A. and S.H. performed the behavior assays and serum hormone measurements, analyzed the resulting data, and wrote the affiliated Methods. B.C.T. designed AR sgRNA and contributed to project focus and manuscript preparation.

## Acknowledgements

We thank K. Aghi, L. Cheadle, E. J. Clowney, E.M. Guthman, N. Johnson, C. Kronk, D. Levenstein, and S. Shea, for comments and discussions. We thank Erika Wee for assistance with microscopy and Imaris software. Mice, cell sorter, GFP nuclei, centrifuge tube, and neuron vector assets in figures 1b, 2a, 4a,j,o,x from BioRender.com. This work was performed with assistance from Cold Spring Harbor Laboratory (CSHL) Shared Resources, including the Animal, Next Generation Sequencing, Flow Cytometry, Microscopy, and Single Cell Core Facilities, which are supported by the National Institutes of Health (NIH) Cancer Center Support Grant 5P30CA045508. NIH grant S10OD028632-01 supports the graphical processing units and large-memory nodes at CSHL. NIH grant S10OD034372 supports the imaging analysis at CSHL. This work was funded by grants from the NIH R01MH113628 (to J.T.), R01MH135937 (to B.C.T and J.T.), R01MH126933 to T.N.T., the Simons Foundation SFARI 736613 and 00017914-0 (to J.T.), The Pershing Square MIND Prize (to J.T.), Howard Hughes Medical Institute Hanna H. Gray Fellowship GT16781 (to S.D.S).

## Methods

### Animals

#### Animal Lines

All animal experiments were conducted under strict guidelines of CSHL Institutional Animal Care and Use Committee. Animals were maintained on 12 h/ 12 h light/dark cycle and given food and water ad libitum and randomly assigned to experimental groups. Previously generated mouse lines used in this study included: C57Bl/6J wild-type, C57BL/6-Esr1tm2.1(cre)And/J abbreviated *Esr1-*Cre^104^, *ROSA26*CAG-Sun1–sfGFP–Myc/J abbreviated *Sun1-GFP*^105^, B6.Cg-Gt(ROSA)26Sortm14 (CAG-tdTomato)Hze/J abbreviated *Ai14*^106^ were obtained from Jackson Labs. B6J.129(B6N)-*Gt(ROSA)26Sor*tm1(CAG-cas9,-EGFP)Fezh/J abbreviated *Cas9* were received from G. Pouchelon. Stimulus animals used in the social behavior assays were C57BL/6J females (Jackson Laboratory) and 129SVE males (Taconic Biosciences). Unless otherwise specified, adult mice were used between 7 to 11 weeks of age.

#### Generation of Moxd1Cre:GFP mice

A cassette encoding mnCre:GFP was inserted 5’ of the initiation codon of the *Moxd1* gene. The 5′ arm (∼8 kb with *Pac*I and *Sal*I sites at 5’ and 3’ ends, respectively) and 3′ arm (∼2.8 kb with *Pme*I and *Not*I sites at 5’ and 3’ ends, respectively) were synthesized by GenScript and PCR amplification from a C57Bl/6 BAC clone and inserted into a targeting construct that contained mnCre:GFP, a frt-flanked Sv40Neo gene for positive selection, and HSV thymidine kinase and *Pgk*-diphtheria toxin A chain genes for negative selection. The mnCre:GFP cassette has a myc-tag and nuclear localization signal at the N-terminus of Cre recombinase, which is fused to green fluorescent protein followed by a SV40 polyadenylation sequence. The construct was electroporated into G4 ES cells (C57Bl/6 × 129 Sv hybrid) and correct targeting was determined by Southern blot of DNA digested with *Eco*RV using a ^32^P-labeled probe downstream of the 3′ arm of the targeting construct. Eight of the 81 clones analyzed were correctly targeted. One clone that was injected into blastocysts resulted in chimeras that transmitted the targeted allele through the germline. Progeny were bred with *Gt(Rosa)26Sor-FLP* recombinase mice to remove the frt-flanked SV-Neo gene. Mice were then continuously backcrossed to C57Bl/6 mice.

Genotyping is performed with 3 primers: 5’ CCAAGTTGGGCTCCCTGG (*Moxd1* forward), 5’ CCTACCACGATGTCTGCCG (*Moxd1* reverse) and 5’ GGCAAATTTTGGTGTACGGTCAG (Cre reverse). The wild-type allele gives a band of ∼300 bp, while the targeted allele gives a band of ∼190 bp after 32 cycles with 20-s annealing at 60 °C.

### Surgeries

#### Gonadectomy

Mice were prepubertally gonadectomized at least one day after weaning between P22-P27. All tools were sterilized with 70% ethanol and a dry heat bead sterilizer. Animals were anesthetized with constant isoflurane, given analgesia with meloxicam, and incision sites sterilized with betadine and ethanol sprays. For ovariectomies (OVX), two 7.5 mm bilateral incisions were made 6 mm rostrodorsally to the flank. Ovaries were excised by cauterizing the immediately proximal oviducts. For orchidectomies (TTX), one 13 mm mediolateral incision on the abdomen 6 mm rostral from the base of the penis was made. Testes were excised by cauterizing the immediately proximal efferent ducts and fat pads, ensuring the epididymis remained intact. The fascias were sutured and epidermis closed with surgical clips. Animals were monitored during recovery for 2 d postoperative and surgical clips were removed 2 w postoperative.

#### Stereotactic Injections

Mice were anesthetized with 1-2% isoflurane and placed on a stereotaxic frame (Harvard Apparatus), with the front teeth fixed in a bite bar and the head stabilized using non-rupturing ear bars. Meloxicam (5 mg/kg) was subcutaneously injected for analgesia. Viruses were delivered into the brain using a glass capillary attached to a nanoinjector (Drummond Scientific, Nanoject III, 3-000-207).

#### Testosterone & Estradiol Supplementation

Implants for testosterone supplementation (TP), sham, and estradiol supplementation (ES) were homemade with SILASTIC implants (Dow Corning, 3.18 mm outer diameter X 1.98 mm inner diameter) sealed at both ends with silicone adhesive, as described in^107,108^. TP implants were filled with 10 mg testosterone propionate (Sigma-Aldrich, T1875, or Steraloids, Inc., A7000-040). Sham control implants were left empty. ES implants were filled with 50 µg estradiol-benzoate (Sigma-Aldrich, E8515) dissolved in 30 µL sesame oil (Sigma-Aldrich, S3547). All surgeries were performed under general anesthesia with 1-2 % isoflurane. A small incision was made in the dorsal neck region, and the implant was inserted subcutaneously, the incision was closed using surgical clips. For stimulus females used in resident–intruder assays, ES implantation was performed at the same time as the ovariectomy. Following implantation, animals were allowed a recovery period of 10 days before behavioral testing. OVX animals were given at least 2 weeks of recovery prior to use in experiments.

### Sex Operationalization

Sex is a multidimensional summary construct spanning multiple biological variables^109,110^ many relevant to our studies, including but not limited to genes, gene expression, sex chromosome complement, hormone composition, gonadal and reproductive status, age, and species. Specific sex-related variables^111^ are central to our experimental, analytical, and theoretical approach, so for rigor and reproducibility we detail our operationalization of sex^112,113^.

#### Sex Variables & Statistics

Sex-related variables explicitly accounted, measured, manipulated, and statistically-powered for analysis in this study include T-levels (high, low, supplemented), gonadal status (intact gonads, GDI, or gonadectomized, GDX), age of development (peri-, mid-, or post- pubertal), sex hormone receptor expression (*Ar*/AR, *Esr1*/ERα), and mating experience. Sex variables measured but not addressed by this study include estrous cycle stage. All other sex variables were implicit by sex categorization. Unless otherwise specified, animals were single-sex housed at time of weaning and were sexually naïve at time of experimental manipulation and/or measurement. Sample-sizes were estimated by power analysis across groups or from previous reports of the smallest predicted effect size for independent sex variables, not sex category^110,111,114^. Details of specific analyses and tests are reported with their corresponding experiments. Results indicate relevant sex variables tested: intact ovaries, F; intact testes, M; ovariectomized, OVX; orchidectomized, TTX; intact testes with control *lacZ* sgRNA, sgCtl; intact testes with mutagenic *Ar* sgRNA, sgAr; intact ovaries with empty implant, FS; intact ovaries with testosterone supplementation, FT; interaction with age of development, Juvenile (P20-P30), peripubertal (P28), adolescent (P35), adult (P50, P50-70). Blood was transcardially collected with a syringe, allowed to coagulate at room temperature for 30 min, and then centrifuged twice at 3,000g for 10 min at 4 °C. Serum was stored at -80 °C. Serum testosterone was quantified using a commercial ELISA kit (DRG EIA-1559), as previously described^122^.

#### Sex Categorization

Animal subjects were sex categorized by visual anatomical inspection at time of weaning (P21). Animals with a small anogenital distance, appearance of clitoris, and visible nipple-line were categorized female; animals with larger anogenital distance, appearance of penis, and no visible nipple-line were categorized male. Gonadal composition was verified upon surgical procedure or postmortem. Estrous cycle was staged in adult F with 1x 20 µL PBS vaginal flush^115^ and subsequent cytology with hematoxylin/eosin staining. Vaginal flushes comprised of pipetting 20 µL of PBS up and down the vaginal opening and drying the solution on a slide at room temperature and then stained with 10% hematoxylin for 5 minutes, counterstained with 0.5% eosin for 1 min, and finally washed with 90% EtOH. Cycle stage was determined based on the proportion of leukocytes, nucleated epithelial cells, and cornified epithelial cells.

### Neuronal Nuclei Purification

Four to five *Esr1*^Cre/+;^*Sun1-GFP*^Lx/+^ animals were pooled for each biological replicate per condition, and nuclei were purified as previously described with minor modification^13^. Animals were deeply anesthetized with ketamine/dexmedetomidine. After gross extraction, the brain was placed on an ice cold 500 µm brain slicing matrix (Kent Scientific). Sections were collected in ice cold homogenization buffer (0.25 M sucrose, 25 mM KCl, 5 mM MgCl2, 20 mM Tricine-KOH, pH 7.8). The BNSTp, mPOA, and MeAp were microdissected with FST Dumont size 5 forceps. For ATAC-seq and BNSTp snRNA-seq, dissected tissue was immediately collected with FST Dumont size 3 forceps into a 1 mL glass tissue grinders (Wheaton) containing a 300 µL solution of homogenization buffer supplemented with 1 mM dithiothreitol, 0.15 mM spermine, 0.5 mM spermidine, and 1x EDTA-free PIC (Sigma Aldrich 11873580001). Homogenization buffer was supplemented with 1 U/µL of RNase inhibitor (Sigma Protector) for all snRNA-seq experiments. For MeAp and mPOA snRNA-seq, tissue was dissected into 1.5 mL DNA Lo-bind tubes and flash-frozen with a dry ice and ethanol bath and stored at -80 °C. Frozen tissue was resuspended in supplemented homogenization buffer, briefly centrifuged, and immediately transferred with pre-coated BSA (30%, Sigma A8577-10mL) and wide-bore P1000 tips into 1 mL glass tissue grinders (Wheaton). Tissue was dounce homogenized first with the loose pestle 15 times. 0.3% IGEPAL CA-630 was added and dounce homogenized with the tight pestle 5 times. After douncing, homogenized samples were diluted to 1 mL with supplemented homogenization buffer (with 1 U/µL RNase inhibitor for snRNA-seq). The suspension was filtered and transferred to a 5 mL Falcon tube with a 35 µm nylon cell-strainer cap, kept on ice for sorting. GFP+ nuclei were collected for each biological replicate using a Sony SH800S Cell Sorter with a 100 µm sorting chip in purity mode with sample pressure between 6 to 8 for ATAC-seq samples, 4 to 5 for snRNA-seq samples. For ATAC-seq, nuclei were collected into a 1.5 mL DNA Lo-bind tube with 1 mL of cold resuspension buffer (10 mM Tris-HCl pH 7.4, 10 mM NaCl, 3 mM MgCl2). For snRNA-seq, nuclei were collected into a BSA precoated (30%, Sigma) 1.5 mL DNA Lo-bind tube with 100 µL of resuspension buffer supplemented with 1% BSA, 1 U/µL RNase inhibitor, and 1mM dithiothreitol.

### ATAC-seq Library Preparation

Each replicate was a minimum of 40,000 GFP+ nuclei from each region, pooled together from 4 – 5 animals of each condition. After sorting, 0.1% Tween-20 was added, nuclei were centrifuged at 500 *xg* for 10 min at 4 °C. The nuclei pellet was resuspended in transposition reaction mix. Tn5 transposition was performed using OMNI-ATAC protocol^116^ with 2.5 µL of Tn5 enzyme (Illumina 20034197) in each 50 µL reaction. Transposition reactions were incubated at 37 °C for 30 minutes on a ThermoScientific thermomixer. Transposed DNA was isolated with MinElute Reaction Cleanup Kit (Qiagen 28206) and eluted with 10 µL of Elution Buffer and stored at -20 °C. Libraries were prepared with NEBNext High-Fidelity 2xPCR Master Mix (NEB M0541) using a standard protocol with five amplification cycles. To achieve optimal ATAC-seq library size, four to six additional PCR amplification cycles were added after qPCR quantification (SYBR Green Comparative CT). Libraries were double-sided size-selected purified with 0.5x and 1.8x AMPure XP beads (Beckman Coulter A63880) to remove primer dimers and >1kb fragments. Library quality was assessed with Agilent Tapestation High Sensitivity D5000 tapes (Extended Data Fig. 1d), library concentration was assessed with a Qubit High Sensitivity dsDNA fluorometer, multiplexed, and sequenced through Novogene with Illumina NovoSeq X Plus Series, Paired-End 150 with a target minimum of 20M filtered paired reads per library, at a mean library size of 37M filtered paired reads per library. Libraries that did not meet minimum size requirements after quality control were resequenced and combined.

### snRNA-seq Library Preparation

After sorting, 50,000-140,000 GFP+ nuclei were pelleted by two rounds of gentle centrifugation (200 *xg* for 2 min each) at 4 °C. After the second centrifugation, the supernatant was carefully removed, leaving approximately 40 µL in the tube. The nuclei were gently resuspended in the remaining volume and immediately processed using the Chromium GEM-X Single Cell 3’ Kit v4 (10x Genomics PN-1000691) according to the manufacturer’s instructions. Libraries were sequenced on an Illumina NextSeq 2000 to a depth of >20,000 reads per cell. Libraries with sequencing depths below 20,000 reads per cell were subjected to additional sequencing.

### Bioinformatics

#### ATAC-seq data processing

All *Esr1* purified ATAC-seq data were processed using the ENCODE ATAC-seq pipeline https://github.com/ENCODE-DCC/atac-seq-pipeline with mm10 reference genome, multimapping=0, atac.true_rep_only=true, and other parameters default. Paired-end reads were adapter-trimmed and aligned using Bowtie2. Duplicate, mitochondrial, and non-properly paired reads were removed, alignments were Tn5-shifted, and peaks called using MACS2 on replicates, filtered on ENCODE mm10 blacklist. CPM-normalized bigwig tracks for visualization were generated using DeepTools bamCoverage (--binSize 1 --normalizeUsing CPM).

#### Adolescent Development ATAC-seq

For each region, a single DiffBind (v3.14.0) object was built from individual replicate BAM and MACS2 narrowPeak files of all 24 libraries per region. Blacklisted regions were removed, count matrix created with dba.count, and consensus peaks recentered to ±200 bp around summits. Counts were normalized against background bins and contrasts across brain region and implant. Pairwise comparisons were tested with edgeR (v4.2.2) generalized linear models (dba.analyze, method = DBA_EDGER_GLM) and reported at FDR < 0.05 and shown as MA plots in Fig. 1c. *k-*means clustering was used to identify sites across all eight conditions per region using DiffBind consensus peakset count matrix as edgeR input. Libraries were normalized using edgeR defaults. Group-means design over all age x gonad conditions were fit with glmQLFit and ANOVA-like test across all 28 comparisons. Differentially accessible sites were called by FDR <0.05 in any contrast. Group-mean per-site CPM values were row scaled and clustered using kmeans. Number of clusters was selected after inspection of gap-statistic, elbow plots, and average silhouette-width diagnostics computed on full DAR matrix (BNSTp *k*=6, mPOA *k*=6, MeAp *k*=5).

Clusters were reordered for presentation from M-open to F-open. Row-scaled ATAC CPM values are shown in Fig. 1f and individual biological replicates in Extended Data Fig. 2c. Significant peaks were annotated with ChIPseeker. *k*-means cluster, mm10 sequences were extracted with bedtools getfasta and motif enrichment was calculated with AME (MEME Suite) using the JASPAR 2020 CORE non-redundant vertebrate database. Enrichment (−log_10_ E-value) and the percentage of true-positive sequences for selected motifs are shown in Extended Data Fig. 2e. The JASPAR AR motif (MA0007.3) is labelled ARE and the ESR2 motif (MA0258.2) is labelled ERE. Individual motif occurrences in each cluster were identified with FIMO using: Ar MA0007.3, ESR2 MA0258.2 position weight matrices and called using FIMO default threshold *q-value*<0.05 (BH corrected). Motifs were reassigned to peaks with GenomicRanges (Fig. 1g).

#### T-DAR comparisons

To relate T-DARs identified here to existing datasets, ARE-containing T-DARs were compared with AR ChIP-seq in mouse epididymis, prostate, and kidney^26^, ERE-containing T-DARs to ERα CUT&RUN from brain^13^. Overlapping loci from cross-region T-DARs were reduced to distinct intervals (GenomicRanges reduce()). ChIP-seq coordinates were lifted over from mm9 to mm10 using liftOver, mm9ToMm10.over.chain, with multi-fragment mappings collapsed to their spanning interval and those crossing chromosomes discarded (≥99.9% interval retention). ERα CUT&RUN data did not require liftOver. Shared overlap was scored on reduced union of all sets by any overlapping intervals of at least one base pair (Extended Data Fig. 2g-i). Each peakset was derived using the definitions and significance thresholds reported in original studies.

#### snRNA-seq Analysis

Raw data were processed with Chromium GEM-X Single Cell 3’ Kit v4 (10x Genomics PN-1000691) and were mapped using Cell Ranger ARC pipeline (v9.0.0) to the mm39 reference genome. Default parameters were used to align reads, count unique transcripts, and filter high-quality nuclei. Individual HDF5 files containing each Esr1-sorted sample from mouse BNSTp, MeAp, and mPOA were loaded into Seurat (Read10X_h5). Nuclei were filtered using stringent QC metrics (<1,000 counts, >20,000 counts, <1,000 features, >5,000 features, >1% mitochondrial genes, Extended Data Fig. 3a). DoubletFinder was used to remove predicted doublets from each sample (nExp = 8% doublet formation rate). Seurat objects for each sample were then merged by brain region (3 adult female and 3 adult male biological replicates each) and integration was performed (IntegrateLayers, method = CCAIntegration, normalization.method = SCT). All further analyses were conducted individually for each region. Genes were normalized and scaled (SCTransform) and principal component analysis was performed (RunPCA). A *k*-nearest-neighbors graph was constructed (FindNeighbors, dims = 1:30), nuclei were clustered (FindClusters, resolution = 0.3), and a UMAP was created to visualize snRNA clusters in 2D space (RunUMAP, dims = 1:30). Clusters containing <450 nuclei were removed. FindMarkers (test.use = MAST) was used to assign cluster markers and cluster identity, replicate and sex were added as metadata features to each Seurat object. The final de novo snRNA-seq clusters are shown in Figure 2b and Extended Data Fig. 3b-c.

Pseudo-bulk RNA-seq analysis was performed to identify sex-differential gene expression in the BNSTp, MeAp, and mPOA snRNA-seq datasets. As previously described^13^, Seurat objects were converted to SingleCellExperiment objects (as.SingleCellExperiment), genes were filtered based on expression (genes with >1 count in ≥5 nuclei), and pseudogenes were removed. Each cluster was subsetted from the main Seurat object in turn and gene counts were summed across each biological replicate. Biological replicates with ≤20 nuclei were excluded from the analysis for that cluster. Differential gene expression analysis across sex was then performed on the filtered, aggregated count matrix using DESeq2 (design = ∼ sex) with alpha = 0.1. Per-cluster sex DEGs were defined as genes with padj < 0.1 and log2FC >±0.5.

#### T-REx gene analysis

In each region, Binding and Expression Target Analysis (BETA^47^) was used to determine whether T-DARs identified in each brain region were overrepresented near M-DEGs. M-DEGs from clusters with significant overrepresentation of T-DARs were designated genes with direct testosterone-regulated expression (T-REx). T-RExs and their associated T-DARs were pooled across significant clusters and regions for motif classification (androgenic: ARE-only, estrogenic: ERE-only, andrestrogenic: both). Gene ontology analysis was conducted with clusterProfiler::enrichGO with a BH-corrected *p*_adj_ < 0.1 cutoff^117^.

#### Mammalian conservation analysis

To assess the conservation of mouse HREs and ATAC-seq peaks in the human genome, we first removed duplicate entries and mapped the remaining coordinates from mm10 to hg38 using UCSC LiftOver^125^ with a minimum remapping ratio of 0.95. Lifted ATAC-seq peaks were further merged using bedtools merge^126^. The lifted motif coordinates were then compared against the 2026 release of the JASPAR database^127^ using bedtools intersect^126^, using a JASPAR score cutoff of >400 for highly confident overlaps.

#### Disease enrichment analysis

Disease ontology enrichment analysis of T-REx gene hormone classes was conducted with DOSE::enrichDO after mouse gene ENTREZID conversion to human, with a BH-corrected *p*_*adj*_ < 0.1 cutoff^118^ (Fig. 3c). We were interested in quantifying the enrichment of the SFARI SPARK gene set, the Fu et al. 2022 ASD and developmental delay (DD) predominant gene sets, and the Zhou et al. 2022 exome-wide gene set in T-REx genes. Human gene symbols were converted to mouse with orthogene^119^ (convert_orthologs, non121_strategy = “drop_both_species”), which resulted in mapping rates >90% for each gene set (298/306 genes for SPARK, 33/36 genes for ASD-predominant, 81/82 genes for DD-predominant, 57/60 genes for exome-wide). To compare enrichment of these gene sets across T-REx gene hormone classes, one-sided Fisher’s exact tests were performed in R using fisher.test (alternative = “greater”) to test for enrichment specifically. Resulting p-values were BH-corrected for multiple comparisons prior to plotting, with significance denoted as * *p* < 0.05, ** *p* < 0.01, *** *p* < 0.001. Two-sided tests were then performed on the same contingency tables to calculate 95% confidence intervals for the odds ratios. All features present in BNSTp, mPOA, and MeAp snRNAseq datasets were included in the background gene set.

### Immunofluorescence Imaging

To visualize AR expression in the *Esr1*^*Cre*^; *Sun1-GFP*^*Lx/+*^-labeled nuclei, immunofluorescence (IF) was performed. Adult (over 8-week-old) mice were perfused with PBS followed by 4% PFA. Brains were removed, post-fixed overnight in 4% PFA at 4°C, cryoprotected in 30% sucrose at 4°C until they sank, embedded in O.C.T. compound and stored at -80 °C until use. The brains were cryosectioned at 40 µm. The brain slices were washed three times with PBS for 10 min each at room temperature. The slices were then blocked in 5% NDS – 0.3% Triton X–100 in PBS for 1 h at room temperature, followed by incubation with rabbit anti–AR antibody (1:500, Abcam, ab52615) and chicken anti–GFP antibody (1:1000, Aves Labs, GFP-1020) in 0.5% NDS – 0.3% Triton X–100 in PBS at 4°C overnight. The slices were washed three times with PBS for 10 min each at room temperature and incubated with Alexa Fluor 647–conjugated donkey anti-rabbit antibody (1:300, Jackson ImmunoResearch Labs, 711–605–152) and Alexa Fluor 488–conjugated donkey anti-chicken antibody (1:300, Jackson ImmunoResearch Labs, 703–545–155) in 0.5% NDS – 0.3% Triton X-100 in PBS for 2 hours at 4°C. The slices were then counterstained with DAPI (1:1000, Sigma-Aldrich, D9542) in PBS for 10 min. The slices were washed three times with PBS for 10 min each at room temperature. Sections were imaged using confocal microscopy (Zeiss LSM910).

### Neuro-seeER viral reporter

*Esr1*^*Cre*^ mice aged 6-10 weeks were anesthetized with isoflurane, injected subcutaneously with meloxicam (5 mg/kg), and placed on a stereotaxic frame. The Neuro-seeER packaged viral construct^49^ was received from and produced by the lab of Ed Van Veen at UCLA. We unilaterally injected with 300 nL of the Neuro-seeER construct, AAV-hSyn-FLEX-FusionRed-mCMV-8xERE-d2EGFP, into the left BNSTp (coordinates: 0.72 mm lateral, 0.24 mm posterior, 3.85 mm ventral from the bregma) at 1 nL/sec. Animals were sacrificed for imaging at least two weeks post-injection. Female mice were inspected daily via vaginal flushing to assess for cycle stage, at least one week post-injection. Female mice in the proestrus stage were perfused as soon as possible. All animals were perfused with PBS followed by 4% PFA. Brains were removed and post-fixed overnight in 4% PFA, cryoprotected in 30% sucrose, embedded in O.C.T. compound and stored at -80 °C until use. The brains were cryosectioned at 40 µm. The brain slices were washed for 10 minutes with DAPI (1:1000, Sigma-Aldrich, D9542) in PBS, followed by 2 washes of PBS for 10 min each at room temperature, prior to being mounted, coverslipped, and stored at -20 °C until use. Slides were imaged at 20x magnification on a confocal microscope (Zeiss LSM780). Z stack images were acquired at 1 µm intervals. Image analysis and data processing were completed using the Imaris software (v11.1, Oxford Instruments, Abingdon, UK) and RStudio (2026.01.0+392). Using Imaris v11.1, a contour was applied to each BNSTp and a 3D surface ROI was generated for each image, background staining was subtracted from fluorescent channels FusionRed and GFP, and 3D surfaces within the ROI identifying positive fluorescent cells, for FusionRed and GFP, were created with an absolute threshold intensity. An automatic absolute threshold intensity was used for identifying FusionRed+ cells and an absolute threshold intensity between 100 and 150 was used for identifying GFP+ cells across images. GFP+ and FusionRed+ surfaces allowed for cell count quantification and calculation of overlap between positive cells.

### Ex-vivo Electrophysiology

#### Slice Preparation

For *ex vivo* electrophysiology, animals were deeply anesthetized with ketamine/dexmedetomidine, mice with vaginal canals were flushed with PBS for *post hoc* estrous staging, and then rapidly perfused with an ice-cold (< 4°C) cutting solution containing 110 mM choline chloride, 25 mM NaHCO_3_, 1.25 mM NaH_2_PO_4_•H_2_O, 2.5 mM KCl, 0.5 mM CaCl_2_, 7 mM MgCl_2_, 25 mM glucose, 11.6 mM sodium ascorbate, and 3.1 mM sodium pyruvate. The brain was rapidly extracted and submerged in ice cold cutting solution. After cooling for 1 minute, the forebrain and cerebellum were coronal resected, brain was hemisected and mounted in ice cold cutting solution on a Campden 9000SMZ vibratome stage with cyanoacrylate glue. 250 µm coronal sections were prepared with steel blade slicing. Slices were transferred and incubated in artificial cerebral spinal fluid (aCSF) containing 118 mM NaCl, 2.5 mM KCl, 26.2 mM NaHCO_3_, 1 mM NaH_2_PO_4_•H_2_O, 2 mM MgCl_2_, 2 mM CaCl_2_ and 20 mM glucose, 304±4 mOsm, at 34 °C to recover for 30 min, then moved to room temperature until use. All solutions were saturated and bubbled constantly with 5%CO_2_/95%O_2_.

#### Data Acquisition

Recovered slices were maintained in a recording chamber with constant perfusion of saturated aCSF at a flow rate of 5 - 6 mL/min warmed to 32 ± 2 °C. *Moxd1*+ neurons were visualized using conventional DIC optics and tdTomato (Ai14) or dTomato (CRISPR) epifluorescence. For CRISPR experiments, location of cells were mapped, and DIC and epifluorescent images taken for post hoc identification. To determine their excitability in current-clamp experiments, patch electrodes (3 – 5 MΩ tip resistance) were backfilled with a solution containing 130 mM K-Gluconate, 5 mM KCl, 10 mM HEPES, 2.5 mM MgCl_2_, 4 mM Na_2_ATP, 0.4 mM Na_3_GTP, 10 mM Na_2_-phosphocreatine, and 0.6 mM EGTA with pH of 7.25 using KOH and adjusted osmolarity of 290±2 mOsm. Electrophysiological signals were acquired using a MultiClamp 700B amplifier and digitized with a DigiData 1440A (Molecular Devices). Preliminary experiments (see Analysis & Statistics) suggested BNSTp^*Moxd1*^ neurons were not spontaneously active upon entering whole-cell configuration. Recordings were rejected if access resistance was greater than 25 MΩ, if resting membrane potential was > -50 mV, or if a passive property changed by more than ±20 %, or bath temperature changed by more than ±1.5 °C during recording. Data for current-clamp recordings were bridge balanced and acquired at 50 kHz and Bessel filtered at 20 kHz. A limited preliminary cohort of neurons were acquired at 10 kHz (see Analysis & Statistics). Across all stably recorded neurons, membrane potentials were measured in response to 1 second current steps ranging from -100 to 300 pA at 10 pA increments. Recordings were not corrected for liquid junction potential, which was calculated to be 15.687 mV at 32 °C. Hemispheres for CRISPR mutagenesis experiments were fixed in cold 4 % PFA in PBS overnight, washed with 1xPBS x 3 for 5 mins, then stored at -20 °C in RNase-free cryoprotectant (50% 0.5M Sucrose in 1xPBS / 50% Glycerol) for post-hoc immunofluorescent validation of AR mutagenesis. Recordings were imported into MATLAB for analysis by converting .abf files using abfload.m^120^ with preprocessed and processed data stored as .mat objects for each recorded cell. Recordings were processed, analyzed, and statistically tested with custom MATLAB scripts and Prism 11.

#### Analysis & Statistics

Preliminary experiments were conducted to assess the range of expected spiking patterns from BNSTp^*Moxd1*^ and to determine sample sizes. Preliminary recordings identified two stereotyped responses to depolarization and divergent passive properties. The first we categorized as “regular spiking” neurons (BNSTp^*Moxd1-RS*^), which fired spikes at low rheobases (10 – 20 pA) with increasing frequency upon further depolarization before entering depolarization block, when additional current silenced the cell (Fig. 4b, Extended Data Fig. 6a, left). The second type fired spikes followed by a pronounced afterdepolarization and then fell silent (BNSTp^*Moxd1-sAD*^), firing high-frequency spike trains only with further sufficient depolarization (Extended Data Fig. 6a, right). BNSTp^*Moxd1-sAD*^ neurons had higher rheobases and had distinct passive properties from BNSTp^*Moxd1-RS*^ neurons (Extended Data Fig. 6b-e). BNSTp^*Moxd1-RS*^ composed most recorded cells (86 of 101 neurons) and while BNSTp^*Moxd1-sAD*^ neurons were less common, we observed them more frequently in adult male animals (Extended Data Fig. 6f). After initial characterization, all recordings were qualitatively categorized by the spiking response, followed by corroboration with passive properties. Responses were in line with previous reports of related BNSTp populations^75,121^. Maximum firing frequency for each neuron was determined by the greatest number of spikes fired during depolarizing current injections. Because recorded *Moxd1+* neurons exhibited a wide range of maximal current injection before depolarization block (30 pA to 300 pA), frequency-current response (FI) curves were constructed using a range of 0 pA – (median + 1 standard deviation) of current injection at peak frequency response across all recorded neurons in an experiment. If all groups passed normality test, a One- or Two-Way ANOVA was conducted based on experimental design, followed by multiple post-hoc comparisons with Tukey correction. For F-I curves, distributions did not pass normality testing and tested using mixed-effect analysis both with cells as individual samples, as well as nested by animals, followed by post-hoc U-tests with BH correction to identify current steps with significantly different responses. No significant differences were found in comparing preliminary cohorts.

#### CRISPR-mediated knockdown

We constructed AAV vectors carrying a U6 promoter–sgRNA cassette and a Cre-dependent dTomato reporter. Briefly, the synthesized U6 promoter–sgRNA cassette with an ApaI site at each end was directly inserted into VTKS2 AAV backbone (Addgene #170853), upstream of the human Synapsin promoter, which controlled a DIO–dTomato reporter (PMID: 38926335). The AAV1-U6–sgRNA–hSyn1–DIO-dTomato was produced by Boston Children’s Hospital Viral Core. *Moxd1-Cre;Cas9* mice (over 6 weeks old) were anesthetized with isoflurane, injected with meloxicam (5 mg/kg) subcutaneously, and placed on a stereotaxic frame. 300 nl of AAV1-U6–sgAr–hSyn1–DIO-dTomato (titer, 2.8 × 10^12 gc/ml) or AAV1-U6–sgLacZ–hSyn1–DIO-dTomato (titer, 2.2 × 10^12 gc/ml) was unilaterally injected into the left BNSTp (coordinates: 0.75 mm lateral, 0.22 mm posterior, 3.80 mm ventral from the bregma) at 1 nl/sec. The animals were used for subsequent experiments at least two weeks after the injection. A cohort of animals were recorded with the electrophysiologist blinded to injected sgRNA (sgCtl *N =* 2; sgAr *N =* 3).

After the ex vivo electrophysiology, the brain slices were postfixed in 4% PFA overnight at 4°C, washed with PBS and cryopreserved in cryoprotectant at -20°C until use. For post hoc IF, the brain slices were washed three times with PBS for 10 min each at room temperature and permeabilized with 2% TritonX-100 in PBS for 1 h at room temperature. The slices were then blocked in 5% NDS – 0.5% TritonX-100 in PBS for 1 h at room temperature, followed by incubation with rabbit anti-AR antibody (1:500) and chicken anti-GFP antibody (1:1000) in 5% NDS – 0.5% TritonX-100 in PBS at 4°C overnight. The slices were washed three times with 0.1% TritonX-100 in PBS for 10 min each at room temperature and incubated with Alexa Fluor 647-conjugated donkey anti-rabbit antibody (1:300) and Alexa Fluor 488-conjugated donkey anti-chicken antibody (1:300) in 5% NDS – 0.5% TritonX-100 in PBS for 2 h at 4°C. The slices were then counterstained with DAPI (1:1000) in 0.1% TritonX-100 in PBS for 10 min. The slices were washed three times with 0.1% TritonX-100 in PBS for 10 min each and rinsed once with PBS for 10 min at room temperature. Sections were imaged using confocal microscopy (Zeiss LSM980). Z-stack images were acquired at 3 µm intervals.

### Social Behavior Assays

Behavior assays were performed as previously described^122,123^. All behavioral assays were conducted at least 1 h after the onset of the dark cycle. Behaviors were recorded under infrared-light illumination (Foscam, FI9821W V2 1280 x 720p 30fps resolution cameras) and analyzed *a posteriori*. Animals (8-9 weeks old) were singly housed for 1 week prior to testing. Each animal was assigned a random identification number; experimenters were blinded to treatment groups from the onset of single housing through the completion of behavioral scoring. All assays were performed in the home cage of the test animal.

#### Behavioral Statistics

Data reporting percentages were analyzed by Fisher’s exact test. All other data are expressed as mean ± S.E.M. and normality was assessed using the Kolmogorov-Smirnov test. Data with a single factor were analyzed by one-way ANOVA followed by Tukey’s post hoc comparison; data that did not pass the normality test were analyzed by Kruskal-Wallis test followed by Dunn’s post hoc comparison. Paired data with two factors were analyzed by two-way ANOVA followed by Tukey’s post hoc comparison. All post hoc comparisons were corrected for multiple comparisons, and p-value < 0.05 was considered significant.

### Software, Code, and Data Availability

Software used to process and analyze data in this study include Prism (GraphPad), R, Python, ATAC-seq Pipeline (ENCODE Project), Cell Ranger ARC (10X Genomics), MATLAB (MathWorks), Imaris (Oxford Instruments), Icy (Institut Pasteur and France-BioImaging), Fiji/ImageJ, MultiClamp & pCLAMP, (Molecular Devices), Visual Studio Code and Excel (Microsoft). Specific versions and packages are detailed in relevant methods sections. Generative large-language models (LLMs) including Claude (Anthropic) and ChatGPT (OpenAI) were used to assist software coding and scripting. All generated code was reviewed by a human. All sequencing data generated in this study is deposited in GSE348007 and will be accessible upon publication of this study. Data from GSE47194 were also analyzed. All electrophysiology recordings will be deposited on publicly available repository upon publication of this manuscript. Other additional data supporting claims made in this study can be accessed by reasonable request of the corresponding author.

---

**Extended Data Figure 1:**
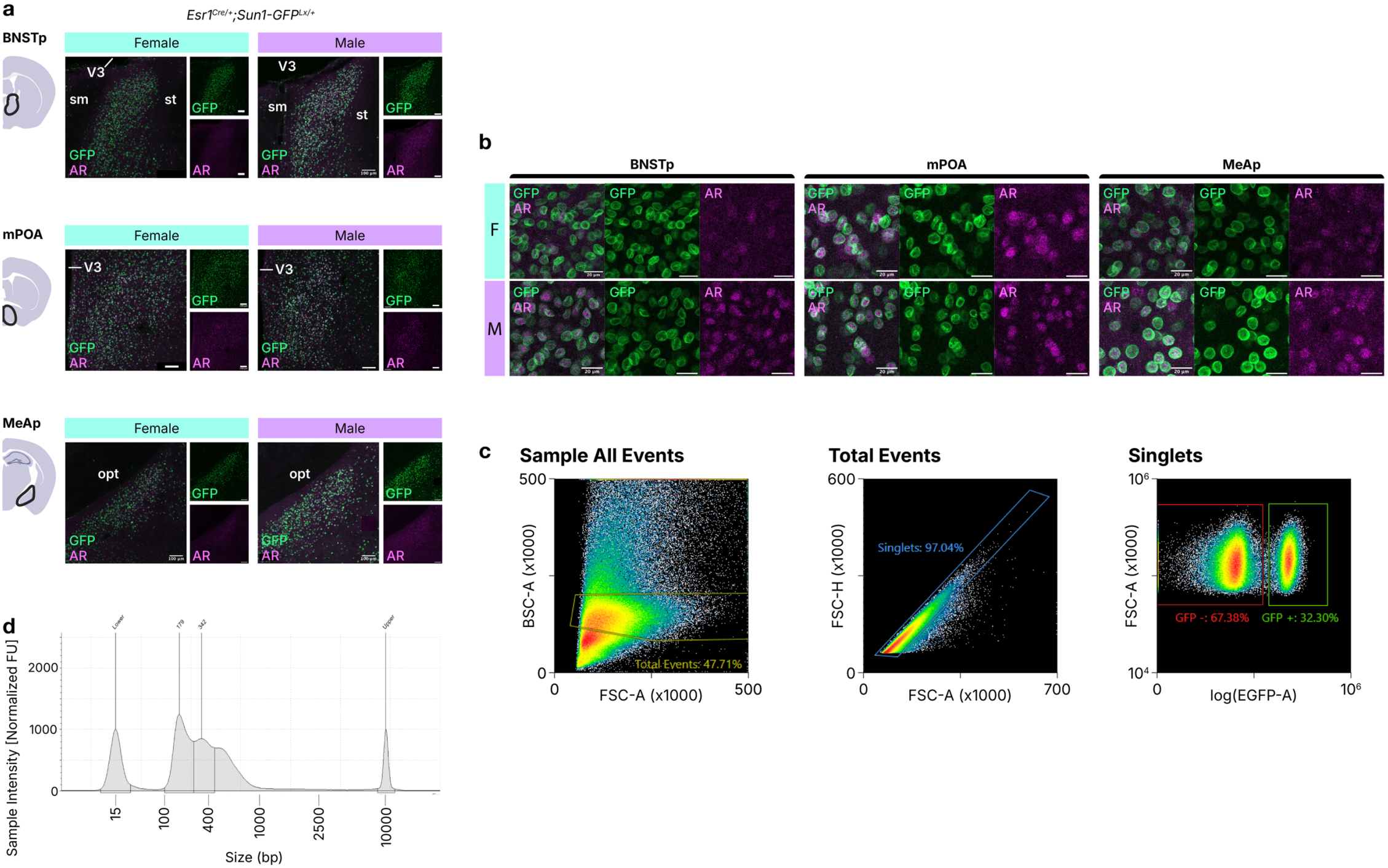
Pubertal ATAC-seq Quality Control. **a,** Example immunohistochemistry images of GFP (green) and AR (magenta) from *Esr1*^*Cre/+;*^*Sun1-GFP*^*Lx/+*^ adult gonadally intact female and male mice from the BNSTp, mPOA, and MeAp. Scale bar 100 μm. V3: third ventricle, sm: stria medullaris, st: stria terminalis, opt: optic tract. **b**, Example high magnification immunohistochemistry images of GFP (green) and AR (magenta) from *Esr1*^*Cre/+;*^*Sun1-GFP*^*Lx/+*^ adult gonadally intact female and male mice from the BNSTp, mPOA, and MeAp. Scale bar 20 μm. **c**, Fluorescence-activated nuclei sorting (FANS) gating strategy for isolating GFP+ nuclei from *Esr1*^*Cre/+;*^*Sun1-GFP*^*Lx/+*^ animals. **d**, Example Tapestation trace of single replicate ATAC-seq library after amplification and purification.

**Extended Data Figure 2:**
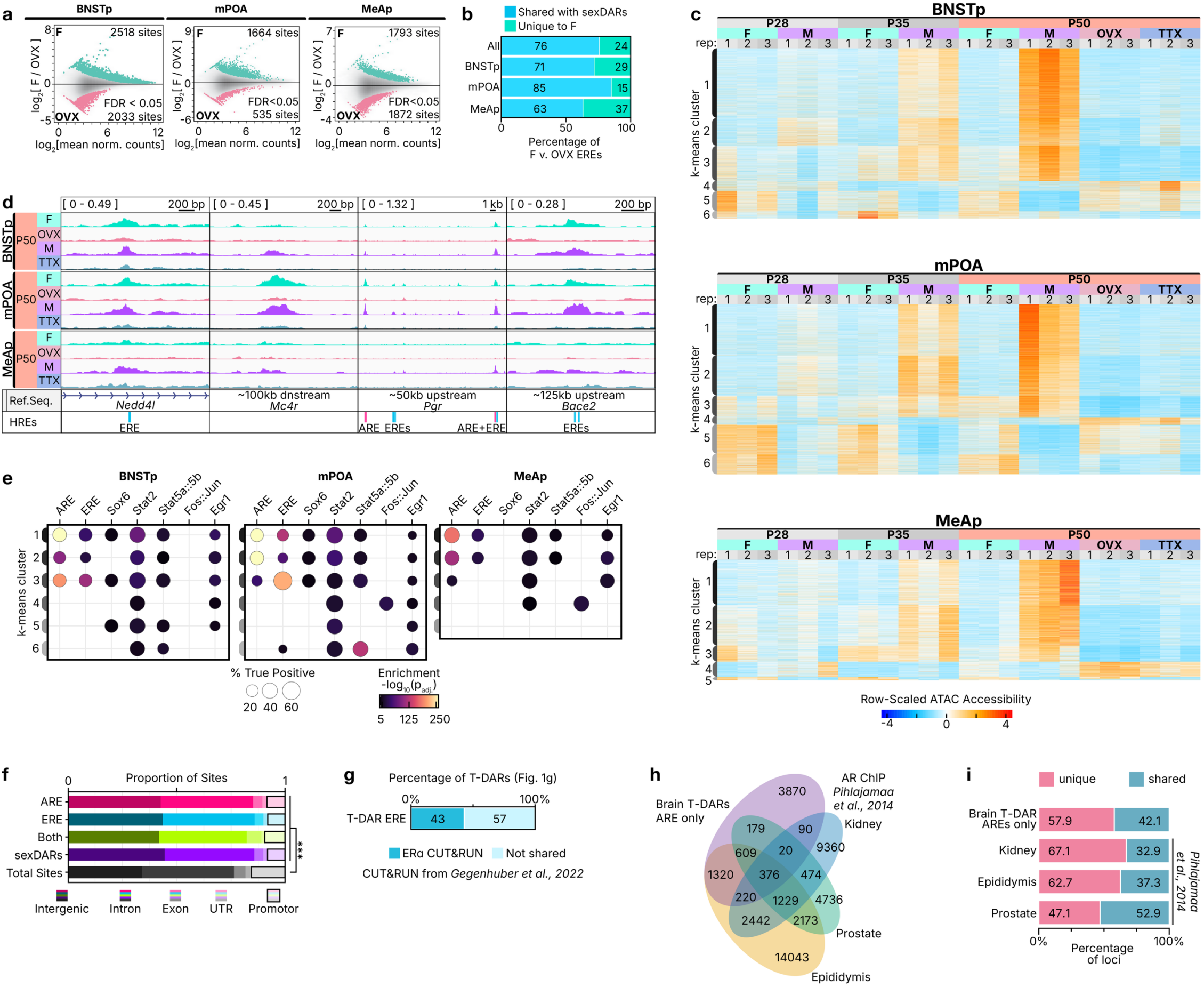
Additional analysis of ATAC-seq data across pubertal hormone surge and T-DARs. **a,** MA plots of differentially accessible peaks (individual points) more accessible in intact females (F, turquoise) or ovariectomized (OVX, red) from BNSTp, mPOA, and MeAp at P50. **b,** Stacked barplots signifying percentage of intact female-open peaks with identified EREs and whether they are shared with peaks identified in comparisons across all ages and gonad statuses (sexDARs from Fig. 1c). **c,** Heatmaps of k-means clustering of differentially accessible sites in the BNSTp, mPOA, and MeAp, with columns ordered by developmental stage, gonadal status and replicate, P28 and P35: intact females (F), intact males (M); P50: F, M, ovariectomized (OVX), orchidectomized (TTX), reps 1-3. Color indicates row-scaled accessibility of site (blue to red, low to high relative accessibility) (edgeR-GLM, FDR < 0.05). **d,** Example ATAC-seq tracks of sites open in P50 intact females (F) vs. ovariectomized (OVX) comparisons in (c), with M and orchidectomized (TTX) tracks. Bottom rows show the reference sequence annotation and the location of detected HREs (ERE in cyan, ARE in magenta). **e,** Dotplots of analysis of motif enrichment sites by k-means cluster. **f,** Proportion of sites by motif (ARE only; ERE only; both, all T-DARs, and all sites) and their annotation by genomic region, from dark to light: intergenic, intron, exon, untranslated regions (UTR), and gene promoters. **g,** Stacked barplots of percentage of T-DARs with EREs and their degree of overlap with ERα CUT&RUN^13^. **h,** Venn diagram of unique and shared ARE-containing sites from Brain T-DARs (this study) and previous published AR ChIP-seq from Epididymis, Prostate, and Kidney^26^. **i,** Percentage of ARE-containing peaks from Brain T-DARs and AR ChIP by peaks that are shared or unique to each assayed tissue.

**Extended Data Figure 3:**
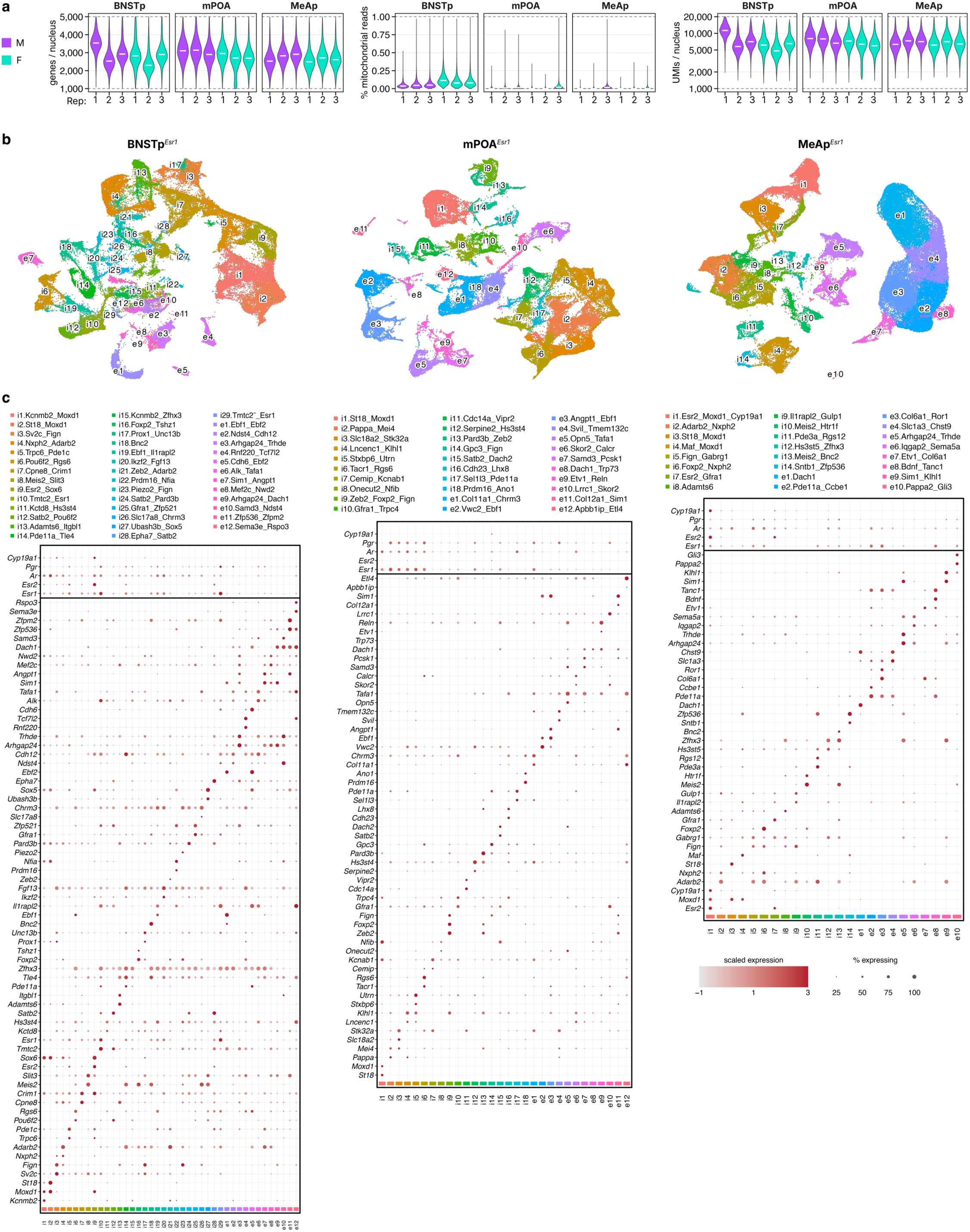
Additional analysis of *de novo Esr1+* snRNA-seq clustering (Legend on next page) **a,** Violin plots of nuclei passing quality control (QC) metrics (dotted line) for P50 *Esr1+* snRNA-seq experiments from the BNSTp, mPOA, and MeAp, split by region and sex (intact males (M, violet), intact females (F, turquoise)). BNSTp (*n*=94498): *n*_M_1_ = 6036, *n*_M_2_ = 15663, *n*_M_3_ = 18886, *n*_F_1_ = 16090, *n*_F_2_ = 19316, *n*_F_3_ = 18507; mPOA (*n*=93550): *n*_M_1_ = 11840, *n*_M_2_ = 16279, *n*_M_3_ = 19265, *n*_F_1_ = 12891, *n*_F_2_ = 15897, *n*_F_3_ = 17378; MeAp (*n*=100419): *n*_M_1_ = 17119, *n*_M_2_ = 15385, *n*_M_3_ = 22649, *n*_F_1_ = 15987, *n*_F_2_ = 12472, *n*_F_3_ = 16807. **b,** Uniform manifold approximation and projection (UMAP) visualizations of snRNA-seq of *Esr1*-expressing neurons in the BNSTp, mPOA, and MeAp from P50 GDI animals and all *de novo* cell-type clusters. **c,** Dotplots of % of nuclei and average expression of (top) steroid hormone genes and (bottom) marker genes in each *de novo* cluster in each region.

**Extended Data Figure 4:**
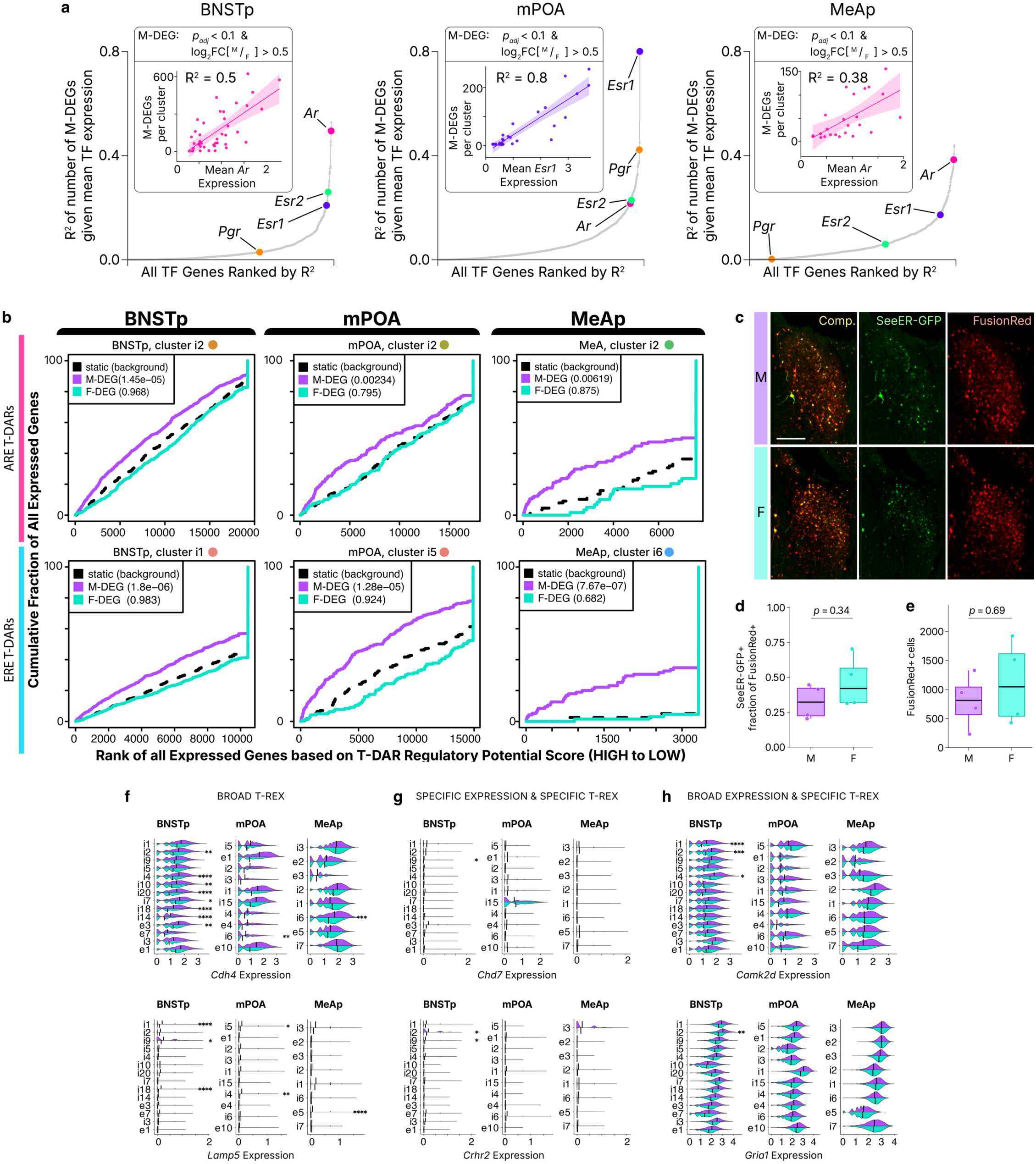
Associating T-DAR HREs and M-DEGs. **a,** For each region, all expressed transcription factors (TFs) ranked by the R^2^ of the linear relationship between mean TF expression and the number of M-DEGs per cluster. Hormone receptors *Ar, Esr1, Esr2*, and *Pgr* are highlighted. Insets: the strongest hormone receptor ∼ M-DEG relationship in each region plotted as number of M-DEGs versus mean receptor expression per cluster. M-DEGs are defined as *p*_adj_ < 0.1 and log_2_FC[M/F] > 0.5 across any cluster.**b,** Example per-cell-type cluster BETA tests for T-DAR enrichment from BNSTp, mPOA, and MeAp. Each panel is all expressed genes, ranked by their regulatory potential score derived from the number of ARE or ERE containing T-DARs within 500 kb of gene TSSs, with cumulative distributions separated by ranked M-DEGs (violet) or F-DEGs (turquoise), or non-differentially expressed genes as background (black dash). The rank distributions are Kolmogorov-Smirnov tested for overrepresentation of genes with high-ranking ARE or ERE regulatory potential, within that cluster. This identifies genes whose cluster-specific differential expression are more likely linked to hormone-ligand-receptor activity at ARE or ERE-containing open chromatin. Significance threshold: p < 0.001 **c,** Representative maximum intensity projections of Neuro-seeER injections in the BNSTp from intact males (violet) and proestrus females (F). FusionRed-positive cells indicate neurons expressing Neuro-seeER construct. GFP-positive cells indicate neurons with estrogen receptor-ERE dependent transcription. Scale bar 200 μm. **d,** Proportion of FusionRed-positive cells that are also GFP-positive in BNSTp of animals injected with Neuro-seeER. **e,** Number of FusionRed-positive cells in BNST of animals injected with Neuro-seeER. **f,** Additional violin plots of example genes with broad T-regulated expression (T-REx) (shared across all three regions) and their expression split by cluster and by sex (intact males M, violet; intact females F, turquoise). **g,** As in f but for example genes with specific expression and specific T-REx. **h,** As in f but for example genes with broad expression and specific T-REx. For (**d, e**), U-tests. For (**f-h**), significance indicates subset of clusters that are BETA-enriched and the sexDEG *p*_adj_ value. ^*^ ***p***_adj_ < 0.05, ^**^ ***p***_adj_ < 0.01, ^***^ ***p***_adj_ < 0.001, ^****^ ***p***_adj_ < 0.0001.

**Extended Data Figure 5:**
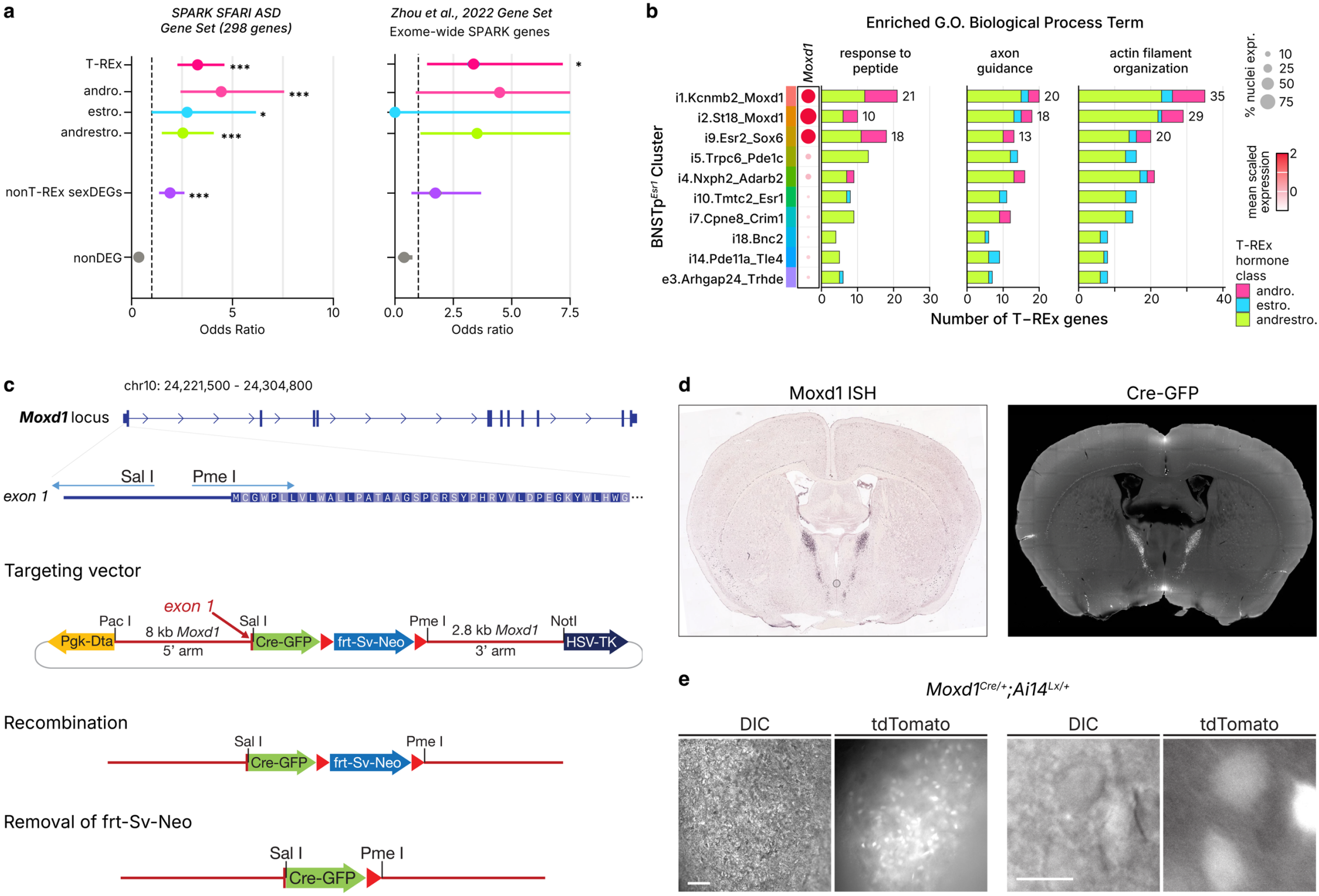
Additional T-REx gene analysis and generation and validation of *Moxd1-Cre* knock-in mouse line. **a,** Odds-ratio and confidence intervals of enrichment for ASD genes from Left: SPARK SFARI gene set and Right: exome-wide SPARK SFARI gene set, with T-REx genes (red), androgenic T-RExs (magenta), estrogenic T-RExs (cyan), and andrestrogenic T-RExs (chartreuse), non T-REx sexDEGs (violet), and non-differentially expressed genes (gray). Dotted black line indicates odds ratio of 1. **b,** Stacked bar plots of number of T-REx genes in gene ontology category by BNSTp^*Esr1*^ cluster, T-REx hormone class, with dotplot of *Moxd1* expression. **c,** Strategy for targeting *Moxd1* locus at exon 1 through insertion of *Cre-*recombinase coding sequence and tagged GFP and an frt-Sv40Neomycin resistance cassette with removal. **d,** (left) *In situ* hybridization images of *Moxd1* expression in the BNSTp and mPOA from the Allen Institute Mouse ISH Brain Atlas (https://mouse.brain-map.org/experiment/show/74357562) and (right) immunofluorescence of *Cre-GFP* from *Moxd1-Cre* knock-in mouse line. **e,** Differential interference contrast (DIC) microscopy and epifluorescence images of *ex vivo* brain slices from *Moxd1*^*Cre/+*^;*Ai14*^*Lx/+*^ animals. Scale bars 50 μm (left) and 20 μm (right).

**Extended Data Figure 6:**
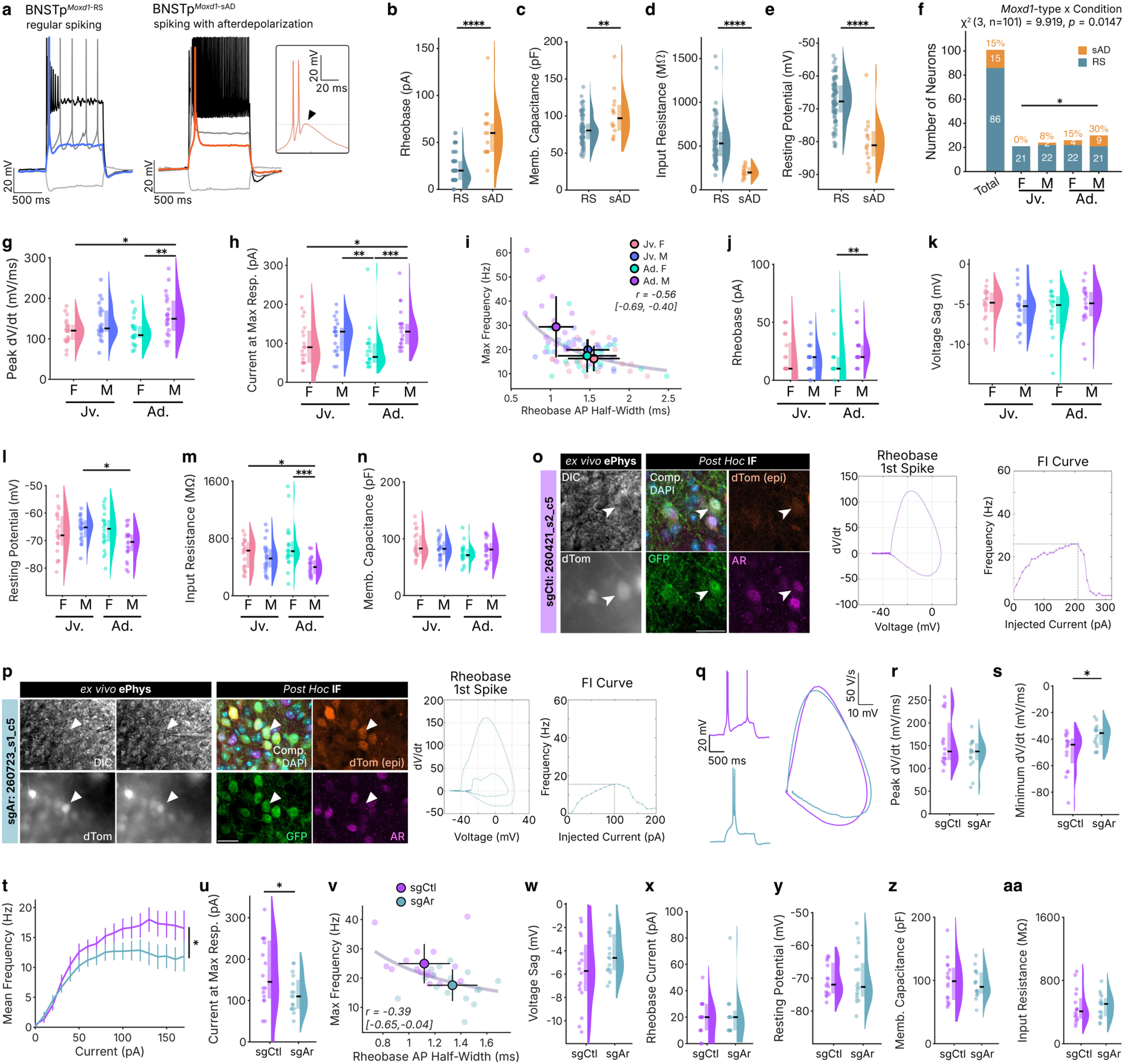
Electrophysiological profiles of BNSTp^*Moxd1*^ neurons and their androgenic modulation. **a,** Exemplary voltage responses of recorded BNSTp^*Moxd1*^ neurons exhibiting two qualitative subtypes, (left, blue) regular spiking (RS) and (right, orange) spiking with pronounced afterdepolarizations (sAD) responses. Hyperpolarizing responses to -50 pA in gray, rheobase responses in color, additional depolarizing responses in medium gray and black. Inset shows characteristic afterdepolarization of BNSTp^*Moxd1-sAD*^ responses, with dotted line indicating spike threshold. **b-e,** Raincloud plots of passive properties of all recorded BNSTp^*Moxd1*^ neurons recorded before and after puberty, pooled by subtypes with RS in blue and sAD in orange (**b,** current eliciting rheobase responses, **c,** membrane capacitance, **d,** input resistance, and **e,** resting potential). **f,** Stacked bar plots of number of neurons by subtype and by Age by GDI group, tested by Chi-square (*p* < 0.05), post-hoc group comparisons by Fisher’s exact with BH correction, Jv. F versus Ad. M *p* < 0.05. **g-n,** Additional properties of BNSTp^*Moxd1-RS*^ neurons before and after puberty. **g,** Peak d*V*/d*t* of BNSTp^*Moxd1-RS*^ rheobase first spikes. **h,** Current injection eliciting peak spike frequency responses. **i,** Individual recorded neuron maximum firing frequencies plotted against the first rheobase spike duration measured in half-width (half to spike maximum from threshold with condition means and standard deviation). Negative power law exponent plot in gray with mean value for each condition and standard deviation plotted. Pearson’s r reported with 95% confidence intervals for log(max frequency) log(half-width) correlation, *p* < 0.001. **j,** Current eliciting rheobase response. **k,** Voltage sag from hyperpolarizing responses at -50 pA current injection. **l,** Resting membrane potential. **m,** Passive input resistances. **n**, Passive membrane capacitances. **o,** Example CRISPR sgRNA *LacZ* control validation after electrophysiological recording. Left: DIC and dTomato epifluorescence during *ex vivo* whole cell patch clamp of candidate cell. Middle: *post hoc* immunofluorescence reconstruction of recorded cell with composite, Cas9-GFP (green), dTomato (epifluorescence), and AR (magenta). Right: Recorded rheobase first spike phase portrait and frequency-current response curve, with maximum firing rate and corresponding current injection step. Scale bar 20 μm. **p,** As in (**o**) but for example CRISPR sgRNA *Ar* knockdown validation after electrophysiological recording. **q-aa,** Properties of BNSTp^*Moxd1-RS*^ neurons recorded from sgCtl (violet) or sgAr (blue). **q,** Left: Example rheobase response voltage traces from recorded BNSTp^*Moxd1-RS*^ regular spiking neurons from sgCtl or sgAr animals. Right: Rheobase first spike phase portraits of left traces, aligned to threshold. **r,** Raincloud plot of peak d*V*/d*t* of rheobase first spike of BNSTp^*Moxd1-RS*^ neurons from sgCtl or sgAr animals. **s,** Raincloud plot of minimum d*V*/d*t* of rheobase first spike of BNSTp^*Moxd1-RS*^ neurons from sgCtl or sgAr animals. **t,** Mean and S.E.M. F-I curves of BNSTp^Moxd1-RS^ neurons from sgCtl or sgAr animals. Significance identified by linear mixed-effect model with cells nested by animal, * *p* < 0.05. **u,** Current injection value eliciting peak spike frequency responses from BNSTp^Moxd1-RS^ neurons from sgCtl or sgAr animals. **v,** Individual recorded neuron maximum firing frequencies recorded plotted against the first rheobase spike duration measured in half-width (half to spike maximum from threshold with condition means and standard deviation). Negative power law exponent plot in gray with mean value for each condition and standard deviation plotted. Pearson’s r reported with 95% confidence intervals for log(max frequency) log(half-width) correlation, *p* = 0.029. **w,** Voltage sag from hyperpolarizing responses at -50 pA current injection. **x,** Current eliciting rheobase response. **y,** Resting membrane potential. **z,** Passive membrane capacitances. **aa,** Passive input resistances. * ***p***_adj_ < 0.05, ** ***p***_adj_ < 0.01, *** ***p***_adj_ < 0.001, **** ***p***_adj_ < 0.0001. 2-way or 1-way ANOVA for normal distributions, (raw or log-transformed) passing Shapiro-Wilk normality test with Tukey HSD post-hoc correction. Nonparametric significance by Mann-Whitney U-test and post-hoc Benjamini-Hochberg corrected testing. FI-curves globally tested with linear mixed-effects model by per animal-nested, post-hoc comparisons by U-test with BH corrections, with significant current steps indicated by bars.

**Extended Data Figure 7:**
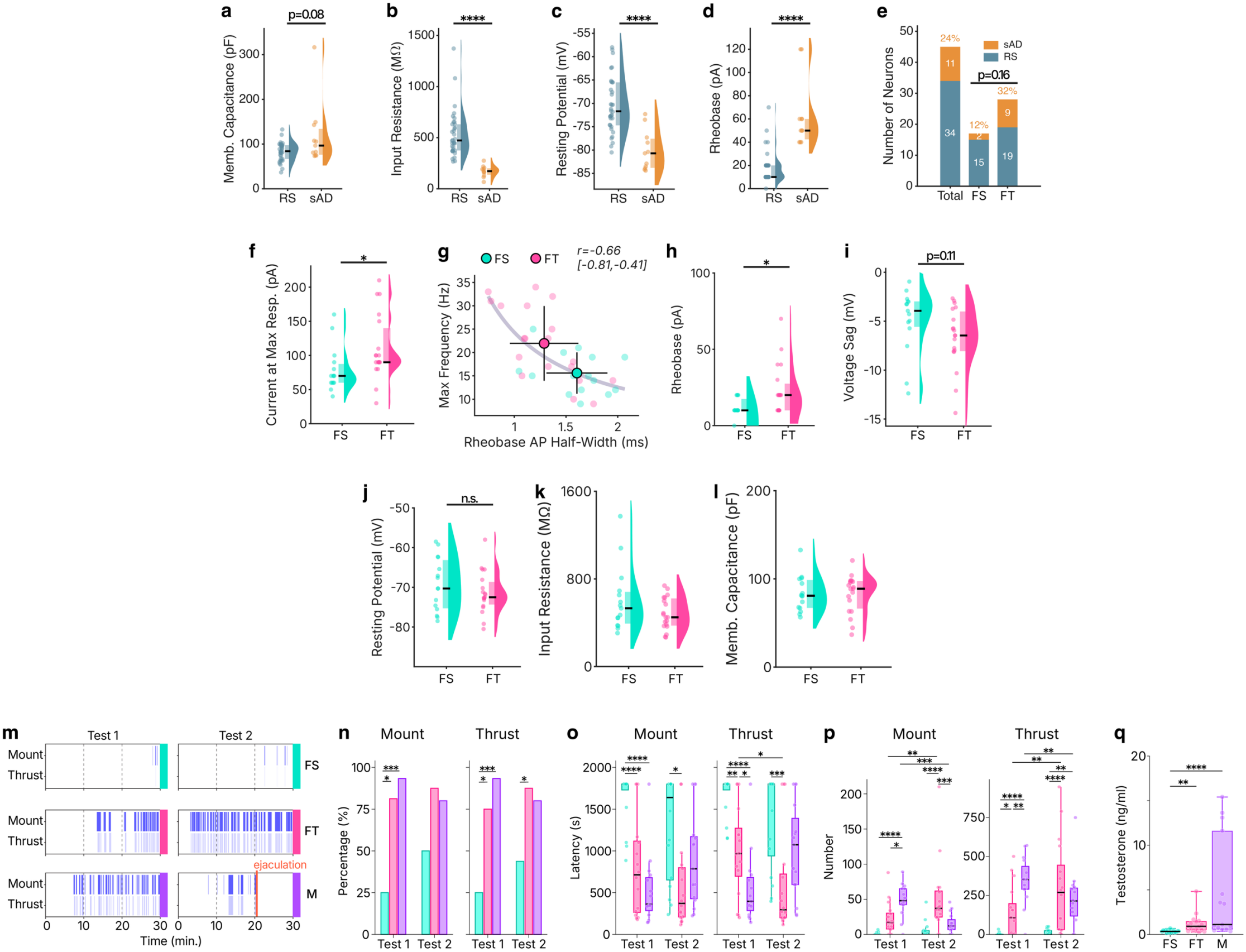
Electrophysiological modulation of BNSTp^*Moxd1*^ neurons by testosterone supplementation. **a-d**, Passive properties of all recorded BNSTp^*Moxd1*^ neurons recorded in intact female animals with empty sham control implants (FS) or TP implants (FT), pooled by subtypes with RS in blue and sAD in orange. **a,** Passive membrane capacitances. **b,** Passive input resistances. **c,** Resting potentials. **d,** Currents eliciting rheobase. **e,** Stacked bar plots of number of neurons by subtype and by implant group. **f-l,** Properties of BNSTp^*Moxd1-RS*^ neurons recorded from FS (turquoise) or FT (magenta). **f,** Current injection eliciting peak spike frequency responses. **g,** Individually recorded maximum firing frequencies recorded plotted against the first rheobase spike duration measured in half-width (half to spike maximum from threshold) from FS and FT animals, with condition mean and standard deviation. Negative power law exponent plot in gray. **h,** Current eliciting rheobase response. **i,** Voltage sag from hyperpolarizing responses at -50 pA current injection. **j,** Resting membrane potential. **k,** Passive input resistances. **l,** Passive membrane capacitances. **m,** Raster plots indicating instances of subject mice mounting or thrusting a receptive female intruder. Intact female with Sham implants (FS, turquoise, *N*=16), intact female with T-implants (FT, magenta, *N*=16), and intact male (M, violet, *N*=15) subject mice, run in 2 cohorts. **n,** Percentage of subject mice exhibiting mounting (left) or thrusting (right) of receptive female intruder. **o,** Latency of subject mice to mount receptive female intruder in seconds. **p,** Number of mounts per subject mice of receptive female intruder. **q,** Serum testosterone levels of FS, FT, and M animals. All tests corrected for multiple comparisons. * ***p***_adj_ < 0.05, ** ***p***_adj_ < 0.01, *** ***p***_adj_ < 0.001, **** ***p***_adj_ < 0.0001. (**n**) Fisher’s exact tests.

